# The J-domain protein Caj1 coordinates extraction and sequestration of mitochondrial precursor proteins at the TOM complex

**DOI:** 10.64898/2026.12.17.774730

**Authors:** Noemi Occhipinti, Georg Bossenz, Jakob Schneider, Lorenz Spänle, Lion Borgert, Christian Neufeld, Rajkumar Singh, Jeannine Engelke, Swadha Mishra, Renata Rose, Enzo Scifo, Axel Mogk, Johannes M. Herrmann, Paul Schanda, Thomas Becker, Janine Kirstein, Fabian den Brave

## Abstract

The translocase of the outer mitochondrial membrane (TOM complex) constitutes the entry site for about 1,000 proteins into mitochondria. Quality control factors such as Msp1 remove translocation-stalled precursor proteins from the TOM complex. Non-imported precursor proteins can be stored in protein deposits, termed MitoStores. How these proteins are transferred from the TOM complex to MitoStores remains unknown. Here, we discovered that the cytosolic J-domain protein Caj1 represents the missing link. Caj1 binds to receptors of the TOM complex to recruit the AAA-ATPase Hsp104 to the translocon upon import stress. Thereby, Caj1 facilitates the transfer of Msp1-extracted precursor proteins from the TOM complex to Hsp104-containing protein deposits. The association of Caj1 with sequestered proteins promotes their Hsp104-dependent disaggregation and degradation by the proteasome. Altogether, the Msp1-Caj1-Hsp104 axis efficiently coordinates extraction, transient deposition and degradation of translocation-stalled precursor proteins to minimize proteotoxic stress for the cell.

## INTRODUCTION

Mitochondrial biogenesis and functions depend on the import of about 1,000 proteins in baker’s yeast *Saccharomyces cerevisiae* and up to 1,500 proteins in humans ^1–3^. The translocase of the outer mitochondrial membrane (TOM complex) forms the entry site for almost all mitochondrial proteins. Subsequently, specific protein translocases sort the imported proteins into the matrix, intermembrane space, outer and inner membranes ^4–7^. The TOM core complex consists of the pore-forming Tom40, three small TOM subunits and Tom22 ^8–10^. The receptor proteins Tom20 and Tom70 bind via Tom22 to the TOM core complex ^11,12^. Tom20 is the primary receptor for precursor proteins that contain a cleavable presequence, while Tom70 promotes the import of hydrophobic and aggregation-prone proteins like carrier proteins ^13–16^. Tom70 contains tetratricopeptide repeats (TPR domains) which form the docking site for Hsp70 and Hsp90 chaperones that guide these precursor proteins to mitochondria ^13,16^.

Mitochondrial proteins are synthesized as precursors on cytosolic ribosomes. Molecular chaperones such as Hsp70 bind to the precursor proteins to keep them in an import-competent, largely unfolded state ^17,18^. Hsp70 chaperones contain an N-terminal ATPase domain and a C-terminal substrate-binding domain ^19^. The hydrolysis of ATP stimulates the closing of the substrate-binding domain of Hsp70 to trap substrate proteins. Repeated cycles of binding and release promote folding of the substrate proteins. The activity of Hsp70 is controlled by co-chaperones. J-domain proteins stimulate via their J-domain the ATPase activity of Hsp70, whereas nucleotide-exchange factors promote the exchange of ADP with ATP to open the substrate-binding domain ^20–22^. J-domain proteins select the substrate proteins and target them to Hsp70 and also play an important role in protein targeting to mitochondria ^17,18,22^. In baker´s yeast *Saccharomyces cerevisiae*, the abundant and multifunctional J-domain proteins Ydj1 and Sis1 have been reported to transport various precursor proteins to TOM receptor proteins ^23–25^, whereas the less abundant Djp1 and Xdj1 are more specialized J-domain proteins ^26,27^. Some hydrophobic mitochondrial precursor proteins are first transported to the surface of the endoplasmic reticulum (ER-SURF pathway) ^27^. Subsequently, Djp1 delivers them from the ER to Tom70 at the TOM complex ^27^. Djp1 also promotes import of Mim1 into the outer membrane ^28^. In contrast, Xdj1 binds to Tom22 to promote import of precursor proteins with a cleavable presequence and of Tom22 itself ^26^. Thus, cytosolic J-domain proteins play an important role in targeting of precursor proteins to mitochondria.

Depletion of the membrane potential, defective protein translocases or premature folding of precursor proteins can block protein transport into mitochondria ^29–32^. Under these conditions, non-imported precursor proteins accumulate in different cellular compartments and cause proteotoxic stress and eventually cell death ^33–36^. Two AAA-ATPases clear such translocation-arrested precursor proteins from the TOM complex in yeast mitochondria. First, Ubx2 recruits the cytosolic AAA-ATPase Cdc48 that extracts the precursor proteins from the TOM complex for proteasomal degradation ^37^. Second, the outer membrane-bound AAA-ATPase Msp1 clears translocation-arrested precursor proteins from yeast and mammalian TOM complexes ^38,39^. The parallel loss of Ubx2 and Msp1 causes a severe growth defect ^37,40^, reflecting the central role of these quality control systems. The cell has implemented several strategies to cope with accumulated mitochondrial precursor proteins. These proteins can be ubiquitylated and degraded by the proteasome ^37,40–43^. To mitigate the proteotoxic stress, mitochondrial precursor proteins can be sorted into different cellular compartments ^44^ or are sequestered into protein deposits, termed MitoStores ^45–47^. MitoStores localize to the mitochondrial surface ^46,48^. Tom70 promotes localization of protein condensates on the mitochondrial surface ^48^, which may include MitoStores. MitoStores are characterized by the presence of the small heat shock proteins Hsp26, Hsp42 and the AAA-ATPase Hsp104. Hsp42 is important to sequester proteins into these deposits, while Hsp104 can disaggregate proteins from such protein deposits ^49–52^. The extracted proteins can either be targeted for degradation or imported into mitochondria when the import stress has ceased ^46,47^. How the precursor proteins are transported from mitochondria to the MitoStores remains unknown.

We report that the J-domain protein Caj1 promotes degradation of non-imported mitochondrial proteins. It associates via Tom20 and Tom70 with the TOM complex, where it facilitates the transfer of Msp1-extracted precursor proteins to Hsp104-containing protein deposits. Caj1 acts as a holdase and prevents protein aggregation in vitro and supports disaggregation by Hsp104. The transient storage of precursor proteins into protein deposits is important for their efficient proteasomal degradation. We conclude that Caj1 coordinates extraction of precursor proteins and subsequent sequestration into protein deposits at the TOM complex to minimize proteotoxic stress for the cell.

## RESULTS

### The cytosolic J-domain protein Caj1 binds via Tom20 and Tom70 to the TOM complex

Tom70 is loosely associated with the TOM complex ^53,54^ and constitutes an important binding site for quality control factors and chaperones ^13,23,27,37,38^. In order to identify the binding partners of Tom70, we used two independent approaches. First, we fused the Biotin ligase TurboID to Tom70 for proximity labelling ^55^. TurboID biotinylates all proteins in the proximity of Tom70, including transient interaction partners. Subsequently, we used streptavidin beads to purify biotinylated proteins and analysed them by mass spectrometry. As expected, a large number of biotinylated proteins were purified. Interestingly, several co-chaperones of Hsp70 were enriched in the elution fraction, including the nucleotide exchange factor of Hsp70, Fes1, and the J-domain proteins Caj1, Djp1 and Xdj1 (Fig. 1a). In a second approach, we fused Tom70 C-terminally with a triple HA-tag and performed affinity purification from whole cell extracts. Using mass spectrometry, we also detected the J-domain proteins Caj1, Djp1, Ydj1, Sis1, the nucleotide exchange factor and Fes1 as well as Hsp70 proteins (Ssa1, Ssa2, Ssa4) (Fig. 1b). As expected, several TOM subunits were detected in both assays, validating our experimental approach to identify binding partners of Tom70 (Fig. 1a,b).

**Figure 1.**
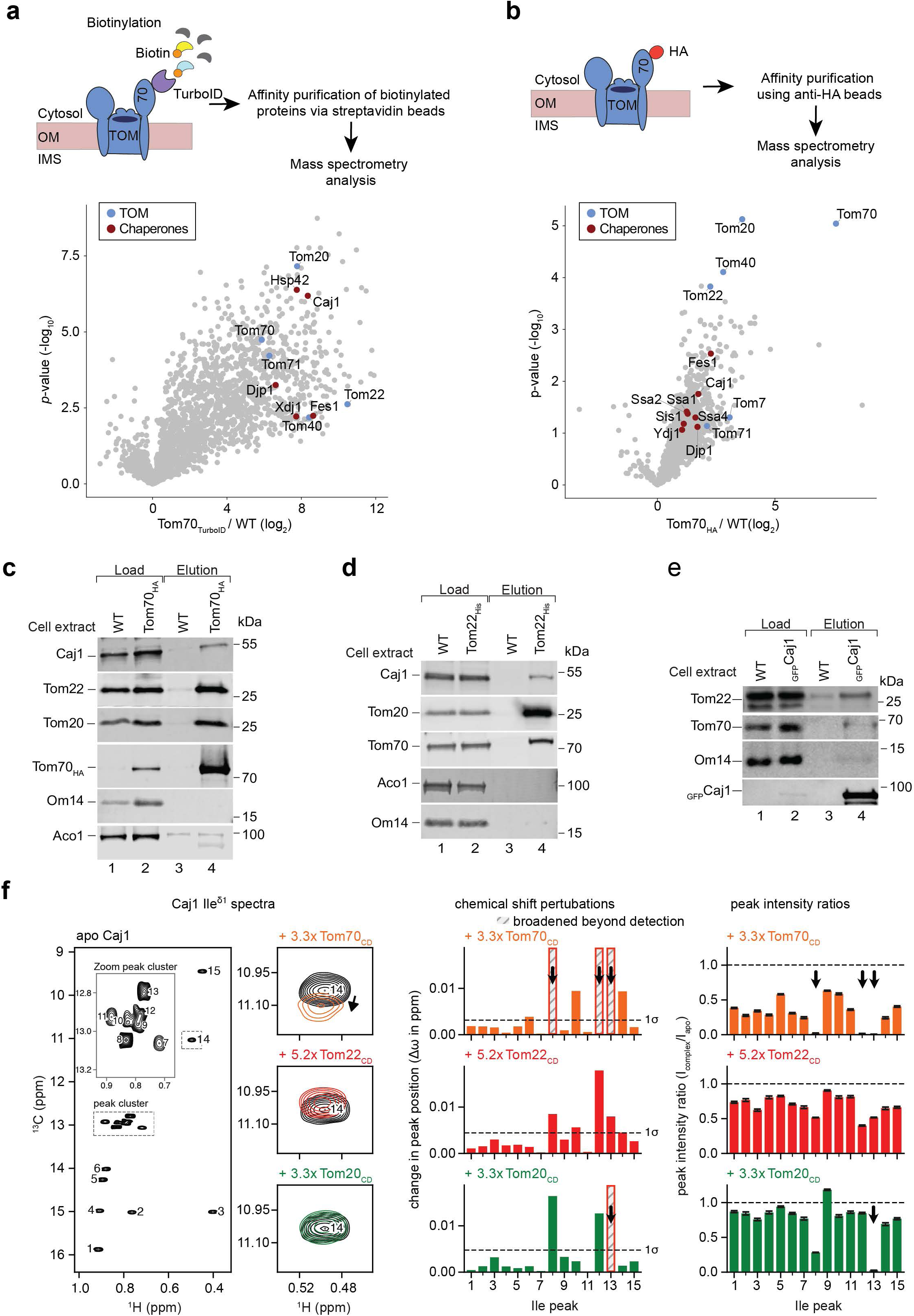
Caj1 binds via TOM receptors to the TOM complex. **(a)** Wild-type (WT) cells and cells expressing Tom70 fused to TurboID were used for proximity labelling. Biotinylated proteins were purified via streptavidin beads and subjected to mass spectrometry. Elution fractions of four independent replicates were analysed by mass spectrometry. The fold change (log_2_) of Tom70_TurboID_ versus WT is plotted against the p-value (-log_10_). **(b)** WT and Tom70_HA_ cells were subjected to affinity purification and analysed by mass spectrometry. Elution fractions of four independent replicates were analysed by mass spectrometry. The fold change (log_2_) of Tom70_HA_ versus WT is plotted against the p-value (-log_10_). **(c)** – **(e)** WT and Tom70_HA_ (c), Tom22_His_ (d) and _GFP_Caj1 (e) cells were subjected to affinity purification and analysed by immunoblotting with the indicated antisera. Load 0.3%; elution 100%. **(f)** Caj1 was labelled with [U-^2^H,U-^12^C],[^1^H,^13^C]-Ileᵟ^1^ and incubated without and with Tom70, Tom22 or Tom20 and analysed by NMR spectroscopy. Arrows and grey bars with red boxes mark peaks with strongly reduced intensity in the complex samples.

While Djp1 and Xdj1 target precursor proteins to mitochondria ^26–28^, a function of Caj1 in mitochondrial protein biogenesis has not been reported yet. Instead, the J-domain protein was linked to protein homeostasis at the plasma membrane and protein targeting to peroxisomes ^56–59^. We generated an antiserum against Caj1 and studied its interaction with the TOM complex. We detected a fraction of Caj1 in affinity purifications of HA-tagged Tom70 and Tom40 (Fig. 1c and Extended Data Fig. 1a) as well as in the pulldowns of His-tagged Tom20 and Tom22 (Fig. 1d and Extended Data Fig. 1b). We confirmed this interaction by co-purification of TOM subunits with GFP-tagged Caj1 (Fig. 1e), revealing that Caj1 binds to the TOM complex. We used nuclear magnetic resonance spectroscopy (NMR) to investigate the interaction of Caj1 with the cytosolic domains of the TOM receptors, using a methyl-directed NMR approach, which is particularly sensitive for large proteins. To this end, we isotope-labelled the δ1 methyl groups of the fifteen isoleucines of Caj1 with NMR-visible isotopes, while deuterating the rest of the protein ([U-^2^H,U-^12^C],[^1^H,^13^C]-Ileᵟ^1^-labelling), allowing to obtain spectra in which each isoleucine features one signal that reports on the local environment. Changes in peak positions and intensities show the interaction of Caj1 with the cytosolic domains of Tom20 (Tom20_CD_) and Tom70 (Tom70_CD_). Changes of some peaks occurred both in the presence of Tom20_CD_ or Tom70_CD_ (such as peaks 8, 13), while other changes were specifically detected with only of the TOM receptor domains (such as peak 14, which is altered in the presence of Tom70_CD_, but not in the presence of Tom20_CD_). Peaks broadened beyond detection (peaks 8, 12, 13 in the presence of Tom70_CD_, peak 13 with Tom20_CD_) are typical for residues central to the interaction of Caj1 with either Tom70_CD_ or Tom20_CD_, since they undergo slow dynamics within the complex. Collectively, these observations indicate that Tom20_CD_ and Tom70_CD_ interact with overlapping but not identical surfaces of Caj1. The spectral changes in the presence of the cytosolic domain Tom22 were smaller, prompting us to add a larger (5.2-fold) excess (Fig. 1f). While we detected some chemical-shift perturbations, their intensity changes are smaller than after incubation with Tom20_CD_ or Tom70_CD_, suggesting that Tom22 interacts only weakly with Caj1. We conclude that Caj1 binds primarily via Tom20 and Tom70 to the TOM complex.

### Caj1 stimulates Ssa1 activity and binds mitochondrial precursor proteins

We studied the localization of mNeonGreen-fused Caj1 by fluorescence microscopy and found the majority of Caj1 in the cytosol and at the plasma membrane, partially overlapping with mitochondria (Fig. 2a) as previously reported ^57^. Caj1 contains an N-terminal J-domain, a defining feature of all J-domain proteins, crucial for its interaction with Hsp70 and for the stimulation of the ATPase activity of Hsp70. Within the J-domain, a conserved His-Pro-Asp (HPD) motif is essential for the allosteric regulation of Hsp70 ^20,60^. Interestingly, Caj1 contains two HPD motifs at positions 34-36 and 38-40 (Fig. 2b). Adjacent to the J-domain, Caj1 contains an X-domain that is not well characterized and has so far only been reported to mediate the membrane association of Caj1 ^57,58,61^. The X-domain is followed by a C-terminal C30 region of unknown function.

**Figure 2.**
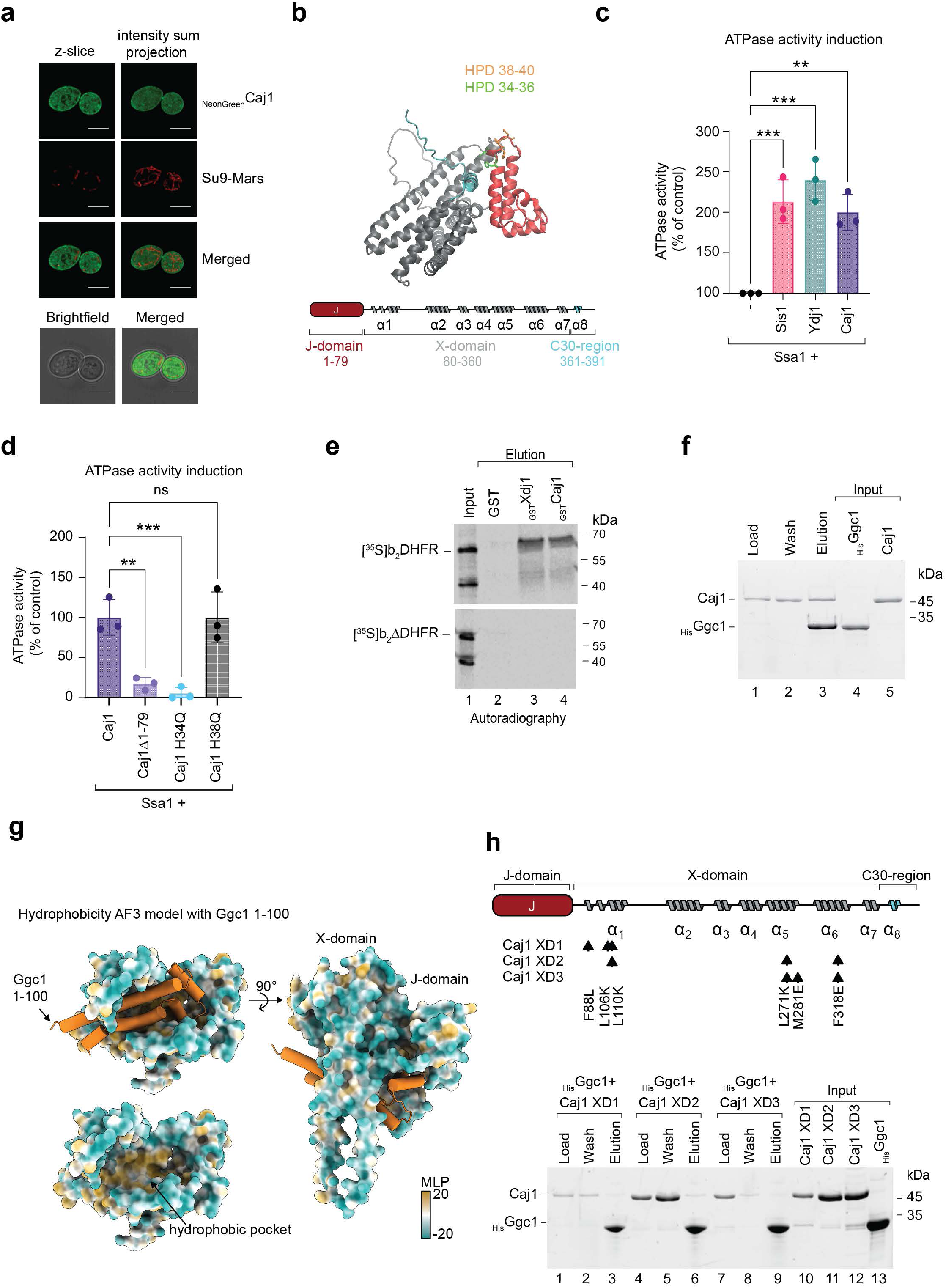
Caj1 stimulates Hsp70 and binds mitochondrial precursor proteins. **(a)** Super-resolution microscopy images of *caj1Δ cells* expressing mNeonGreen fused Caj1 and Su9 fused to mars. Microscopy images are shown as single z-slices (left) and as orthogonal projections along the z-axis (right). The individual channels are shown on the top. Scale bars are 5 µm. **(b)** Structural prediction of Caj1 and the domains of Caj1 using AlphaFold Monomer 2. Caj1 has an N-terminal J-domain (red), followed by an X-domain of unknown function (grey) and a C-terminal region, C30, with charged amino acids (cyan). The J-domain contains two HPD motifs, HPD 34-36 and HPD 38-40. **(c)** ATPase activity of Ssa1 in the absence or presence by Sis1 (red), Ydj1 (green) and Caj1 (purple). The ATPase activity of Ssa1 alone was set to 100% (control) and used to normalise the ATPase activity. The analysis was performed in triplicates; error bars are the standard deviation of the replicates and statistical significance was tested using one-way ANOVA (***p ≤ 0.001; **p ≤ 0.01; ns not significant). **(d)** ATPase activity of Ssa1 upon stimulation by Caj1 and the variants: Caj1Δ1-79, Caj1H34Q and Caj1H38Q. The ATPase activity of Ssa1 with wild-type Caj1 was set to 100% (control) and used to normalise the ATPase activity upon induction by the Caj1 variants. The analysis was performed in triplicates; error bars are the standard deviation of the replicates and statistical significance was tested using one-way ANOVA (***p ≤ 0.001; **p ≤ 0.01; ns, not significant). **(e)** ^35^S-labelled precursor of *b_2_*-DHFR or *b_2_*Δ-DHFR were incubated with GST, _GST_Xdj1 or _GST_Caj1 coupled to glutathione sepharose. Input (5%) and bound fraction (100%) were analysed by autoradiography. **(f)** His-tagged Ggc1 was coupled to Ni-NTA agarose and incubated with recombinantly expressed Caj1. Input (3%), load (3%), wash (3%) and elution (1.2%) fractions were analysed by SDS-PAGE and Coomassie-straining. **(g)** Alphafold3 structure of Caj1 in complex with Ggc1 (1-100). The structures are shown in cartoon representation. In the left panels color code is the calculated hydrophobicity score (molecular lipophilicity potential (MLP) surface map), cyan: hydrophilic, gold: hydrophobic, Ggc1 is shown in orange. **(h)** Upper panel, schematic representation of the C-terminal portion of Caj1. Used point mutations of the X-domain are indicated. Low panel, His-tagged Ggc1 was coupled to Ni-NTA agarose and incubated with recombinantly expressed Caj1 mutants. Input (3%), load (3%), wash (3%) and elution (1.2%) fractions were analysed by SDS-PAGE and Coomassie-straining.

We tested the ability of Caj1 to stimulate the ATPase activity of the major cytosolic Hsp70 in yeast, Ssa1, using purified proteins. We could indeed observe an activation of Hsp70 upon addition of Caj1 to a level comparable to that with the well-characterized J-domain proteins Sis1 and Ydj1 (Fig. 2c). Next, we analysed the contribution of the two HPD motifs of Caj1 to the Hsp70 ATPase activation. For that, we introduced point mutations, H34Q and H38Q and also generated a deletion variant lacking the J-domain (Δ1-79) as negative control. Caj1_Δ1-79_ and Caj1_H34Q_ but not Caj1_H38Q_ failed to stimulate the ATPase of Ssa1, suggesting that only the first HPD motif of Caj1 is required for the activation of ATPase activity of Ssa1 (Fig. 2d). Also, the binding of the Caj1_H34Q_ variant to Ssa1 is largely blocked compared to Caj1 wild-type (Extended Data Fig. 2).

We asked whether Caj1 binds substrates such as mitochondrial precursor proteins. To address this question, we coupled purified GST-fused Caj1 and as a control _GST_Xdj1 to an affinity matrix and subsequently incubated them with the ^35^S-labelled precursor of cytochrome *b_2_* fused to the mouse dihydrofolate reductase (*b_2_*-DHFR). We used two variants of the *b_2_*-DHFR precursor: *b_2_-*DHFR contains a hydrophobic inner membrane sorting signal, which directs the protein into the inner membrane. *b_2_*Δ-DHFR lacks the hydrophobic segment and is transported into the matrix. Only the *b_2_*-DHFR precursor, but not *b_2_*Δ-DHFR, bound efficiently to _GST_Caj1 and to _GST_Xdj1 (Fig. 2e), indicating that Caj1 like Xdj1 ^26^ binds to hydrophobic segments of the precursor protein. Supporting this view, we performed a pulldown experiment in which the purified hydrophobic carrier Ggc1 was immobilised on an affinity resin prior to addition of Caj1. Caj1 bound efficiently to the hydrophobic membrane precursor protein (Fig. 2f). Structural modelling of Caj1 together with Ggc1_1-100_ using AlphaFold3 revealed that the X-domain of Caj1 forms a hydrophobic groove, which can accommodate transmembrane domains of Ggc1_1-100_ (Fig. 2g). Based on this structural model, we introduced charged residues in the hydrophobic groove of the X-domain of Caj1. Circular dichroism shows that these Caj1 variants have the same secondary structure like wild-type Caj1, suggesting that the mutations do not alter the structure (Extended Data Figure 3). These point mutants disrupted the binding of Caj1 to the carrier protein (Fig. 2h). We conclude that Caj1 stimulates cytosolic Hsp70 and binds to hydrophobic segments of mitochondrial precursor proteins via its X-domain.

### Caj1 promotes degradation of non-imported mitochondrial precursor proteins

The association of Caj1 with the TOM complex and precursor proteins indicates that the J-domain protein could play a role in mitochondrial function. To test this possibility, we deleted *CAJ1* in yeast and studied the growth of the obtained deletion strain on different carbon sources. Remarkably, loss of Caj1 affects the growth on medium with glycerol as a carbon source, but not on medium supplemented with glucose to allow fermentative growth (Fig. 3a). In media containing glycerol as a carbon source, cell growth depends on mitochondrial respiration since the breakdown of glycerol in glycolysis does not lead to net ATP production. Thus, Caj1 promotes cell growth when full mitochondrial activity is required. For comparison, the growth of the strains *djp1*Δ and *xdj1*Δ was either not or only mildly reduced, respectively (Fig. 3a) ^26^.

**Figure 3.**
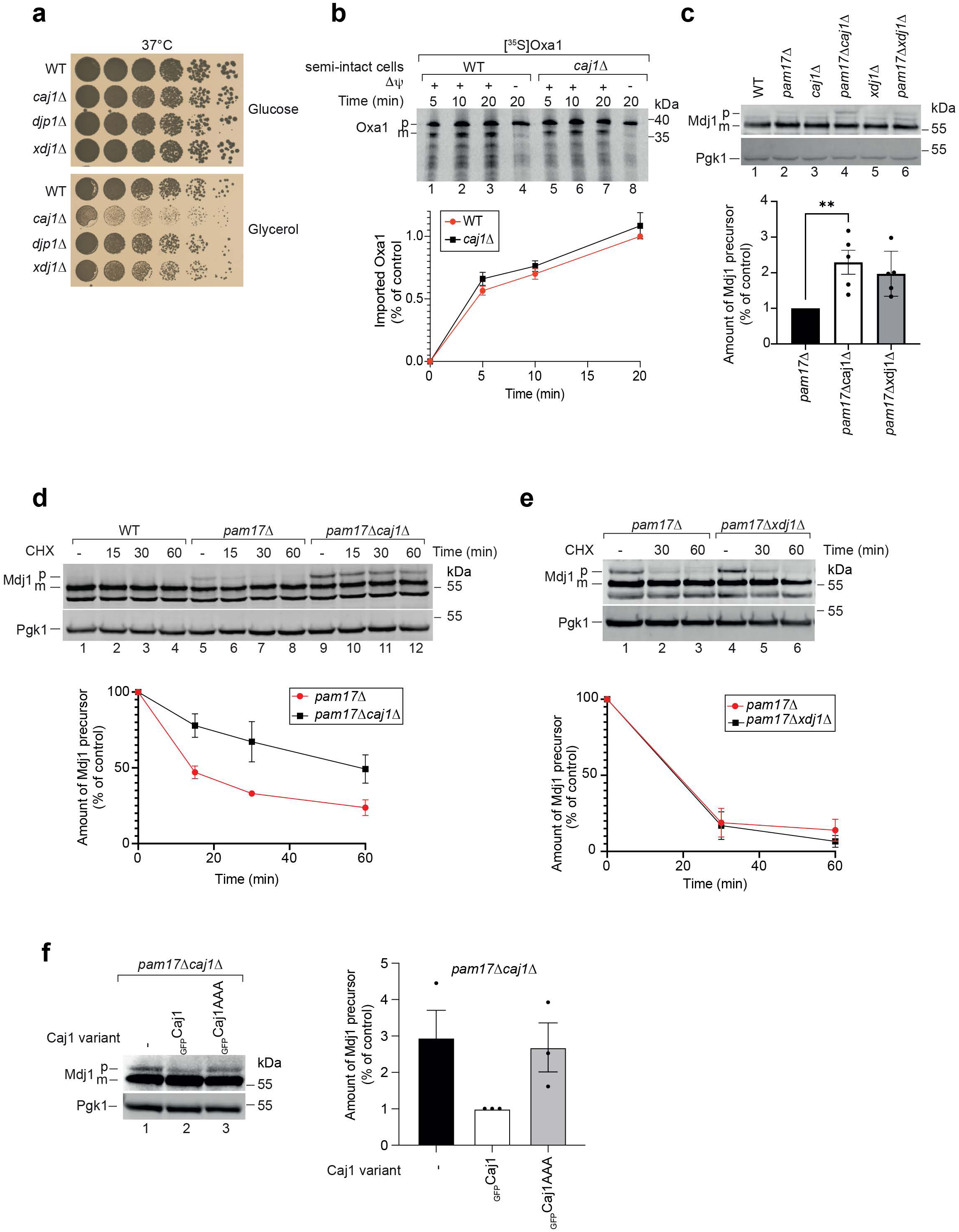
Caj1 promotes removal of non-imported mitochondrial precursor proteins. **(a)** Growth of serial dilutions of wild-type (WT), *caj1Δ*, *djp1Δ* and *xdj1Δ* on glucose or glycerol-containing medium at 37°C. **(b)** Import of ^35^S-labelled Oxa1 into WT and *caj1*Δ semi-intact cells. In control reactions, the membrane potential was depleted. Lower panel, quantification of the import reaction. The last import time point in WT semi-intact cells was set to 100% (control). Depicted are mean values of four independent experiments with their S.E.M.. **(c)** Protein levels of WT, *caj1*Δ, *pam17*Δ, *caj1*Δ *pam17*Δ, *xdj1*Δ and *xdj1*Δ *pam17*Δ cells were analysed by immunoblotting of the indicated antisera. p, precursor form of Mdj1, m, mature form of Mdj1. Lower panel, quantification of the Mdj1 precursor levels in the indicated mutant cells. The Mdj1 precursor level in *pam17*Δ cells was set to 100% (control). Depicted are the mean values of five independent experiments with their S.E.M.. **(d)** and **(e)** WT, *pam17*Δ and *pam17*Δ *caj1*Δ (d) and *pam17*Δ and *pam17*Δ *xdj1*Δ (e) were treated with cycloheximide (CHX) for the indicated time points. The protein levels were analysed by immunoblotting with the indicated antisera. p, precursor of Mdj1, m, mature Mdj1. Lower panel, quantification of the Mdj1 precursor levels in the indicated mutant cells. Time point 0 was set to 100% (control). Depicted are mean values of three independent experiments with their S.E.M.. **(f)** Protein levels of *caj1*Δ *pam17*Δ containing an empty plasmid (EV), _GFP_Caj1 or _GFP_Caj1HPD34-36AAA were analysed by immunoblotting of the indicated antisera. p, precursor form of Mdj1, m, mature form of Mdj1. Lower panel, quantification of the Mdj1 precursor levels in the indicated mutant cells. The Mdj1 levels in *pam17*Δ *caj1*Δ was set to 100% (control). Depicted are the mean values of three independent experiments with their S.E.M..

We wondered whether Caj1 promotes protein targeting to mitochondria. The steady-state levels of several mitochondrial proteins were not changed in *caj1*Δ cells grown under respiratory conditions (Extended Data Fig. 4a). The TOM complex and respiratory chain supercomplexes are normally formed (Extended Data Fig. 4b). We studied the import of ^35^S-labelled *b_2_*-DHFR and *b_2_*Δ-DHFR into isolated *caj1*Δ mitochondria (Extended Data Fig. 4c). Upon import, *b_2_*-DHFR is processed twice by the mitochondrial processing peptidase and by the inner membrane protease (IMP) that cleaves off the inner membrane anchor for its release into the intermembrane space. The *b_2_*Δ-DHFR precursor is transported into the matrix and only processed by the mitochondrial processing peptidase. Thus, in addition to precursor proteins, the processing intermediates and the mature protein can be detected in the import assay. In the control reaction, depletion of the membrane potential blocks the formation of both the processing intermediate and the mature protein (Extended Data Fig. 4c). Using this approach, we could not detect any difference in the import of these model precursor proteins when comparing wild-type and *caj1*Δ mitochondria (Extended Data Fig. 4c), revealing that *caj1*Δ mitochondria are import-competent. This classical import assay with ^35^S-labelled precursor proteins does not allow to define the role of cytosolic factors since the precursor proteins were produced in rabbit reticulocyte lysate and imported into isolated yeast mitochondria. Yeast cytosolic factors are largely missing in this experimental set-up. Therefore, we studied the import of the hydrophobic precursor Oxa1 into semi-intact cells, which has been used to determine the role of Djp1 in transport of Oxa1 from the ER to mitochondria ^27^. The import of Oxa1 in semi-intact *caj1*Δ cells was comparable to wild-type semi-intact cells as shown by the formation of the mature Oxa1 (Fig. 3b), indicating that Caj1 is not critical for the targeting of the Oxa1 precursor to mitochondria.

We next asked whether Caj1 plays a role in the quality control of mitochondrial precursor proteins. To accumulate precursor proteins, we deleted *PAM17* in wild-type, *caj1*Δ and as control in *xdj1*Δ cells. Pam17 is the only non-essential subunit of the presequence translocase associated motor (PAM) ^62^. The loss of Pam17 delays protein import, leading to the accumulation of non-imported Mdj1 precursor proteins that can be detected by their larger size compared to the imported and processed mature protein (Fig. 3c) ^26,37,63^. Strikingly, Mdj1 precursor proteins were enriched in *caj1*Δ *pam17*Δ cells to comparable extend like in *xdj1*Δ *pam17*Δ cells (Fig. 3c). We performed a protein stability assay using a chase in the presence of cycloheximide to block de novo protein synthesis. In *pam17Δ* cells, the Mdj1 precursor was removed over time, whereas its degradation was impaired in *caj1*Δ *pam17*Δ cells (Fig. 3d). In contrast, the accumulated precursor protein is rapidly degraded in *xdj1*Δ *pam17*Δ cells (Fig. 3e). This finding reveals that Caj1 promotes degradation of the non-imported precursor proteins, whereas Xdj1 targets the precursor proteins to mitochondria ^26^. To test whether Caj1 requires Hsp70 for this role in promoting protein degradation, we performed *in vivo* complementation of the *caj1*Δ *pam17*Δ strain with either wild-type Caj1 or Caj1_AAA_ (mutation of the first HPD motif to AAA) fused to GFP. The expression of wild-type _GFP_Caj1 caused a decrease of the Mdj1 precursor, while the expression of _GFP_Caj1AAA failed to reduce the Mdj1 precursor (Fig. 3f). We conclude that Caj1 cooperates with Hsp70 to promote the degradation of non-imported mitochondrial precursor proteins.

### Caj1 is linked to protein quality control at the TOM complex

We have shown that Caj1 promotes degradation of mitochondrial precursor proteins and binds to the TOM complex. Therefore, we asked whether Caj1 is functionally linked to quality control factors like Ubx2 and Msp1 that act at the TOM complex (Fig. 4a) ^37,38^. We generated double deletion strains of *CAJ1* together with deletion of either *MSP1* or *UBX2* and compared their growth to that of wild-type and the single deletion strains. The *ubx2*Δ *caj1*Δ strain displays a synthetic growth defect on respiratory growth conditions (Fig. 4b). In contrast, no additional growth defect was observed for the *msp1*Δ *caj1*Δ deletion strain (Fig. 4b). Furthermore, we detected an accumulation of non-imported precursor proteins of Rip1 and Mdj1 in *ubx2*Δ *caj1*Δ cell extracts, but not in the individual deletion mutants (Fig. 4c). To test whether the removal of precursor proteins was impaired, we depleted the membrane potential by treatment with CCCP to accumulate precursor proteins and chased the samples in the presence of cycloheximide to block de novo protein synthesis. The clearance of the Ilv2 and Rip1 precursor was impaired in *ubx2*Δ *caj1*Δ, but not changed in *msp1*Δ *caj1*Δ cells and in the single deletion strains (Fig. 4d).

**Figure 4.**
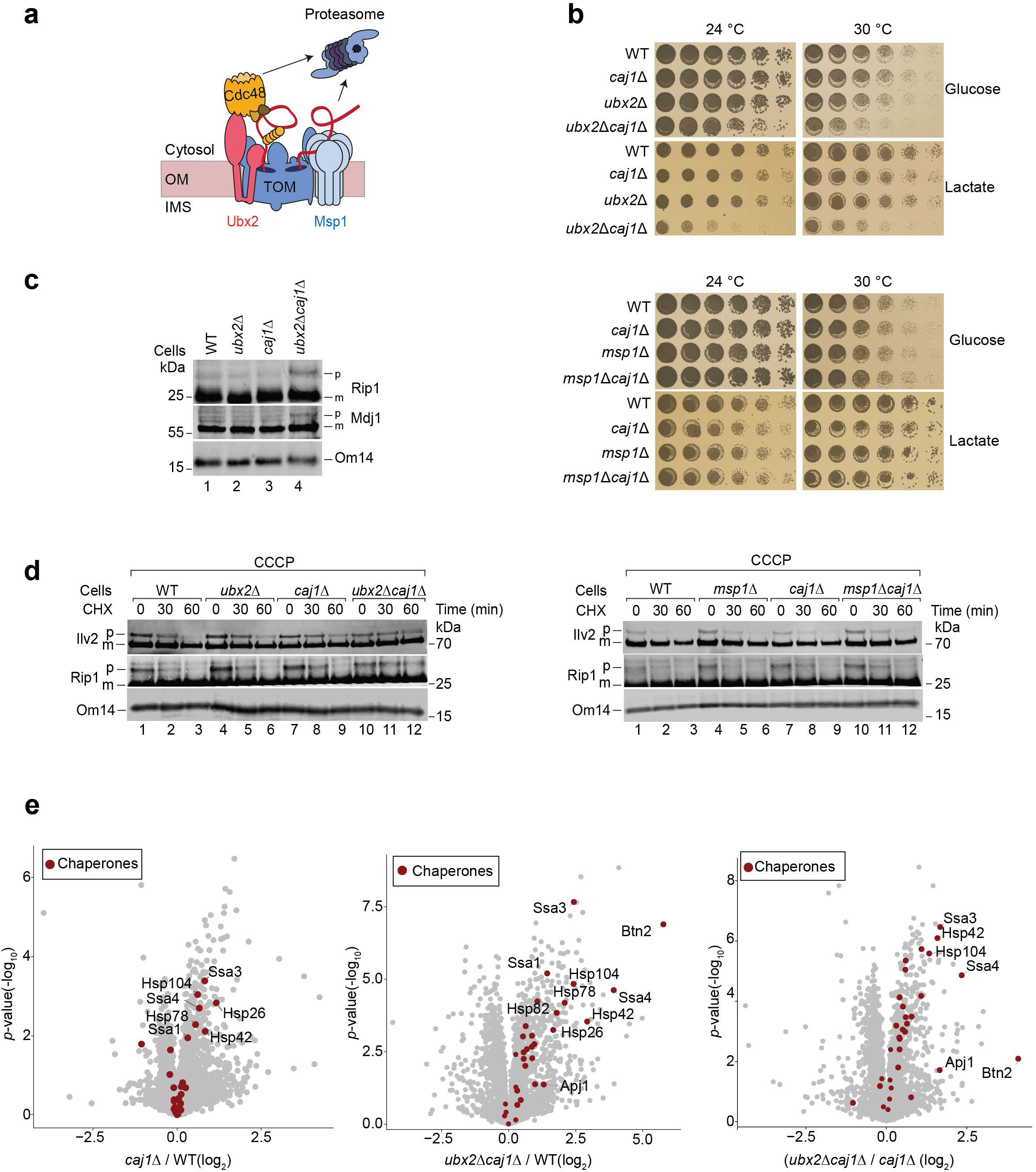
Caj1 is linked to mitochondrial quality control. **(a)** Model of protein quality control factors at the TOM complex. **(b)** Growth of serial dilutions of wild-type (WT), *caj1*Δ, *ubx2Δ caj1Δ* (a) as well as WT, *caj1Δ*, *msp1*Δ and *msp1Δ caj1Δ* on glucose or lactate-containing medium at the indicated temperature. **(c)** Protein levels of WT, *caj1Δ*, *ubx2*Δ and *ubx2Δ caj1*Δ cells were analysed by immunoblotting of the indicated antisera. p, precursor form of mitochondrial proteins, m, mature form of mitochondrial proteins. **(d)** WT, *ubx2*Δ, *caj1*Δ and *ubx2Δ caj1*Δ (upper panel) as well as WT, *msp1*Δ, *caj1*Δ and *msp1Δ caj1*Δ (lower panel) were treated with cycloheximide (CHX) for the indicated time points. The protein levels were analysed by immunoblotting with the indicated antisera. p, precursor of mitochondrial proteins, m, mature form of mitochondrial proteins. **(e)** Volcano plots of proteomic analysis of cell extracts from *caj1Δ* versus WT (left), *ubx2Δ caj1Δ* versus WT (middle) and *ubx2Δ caj1*Δ versus *caj1*Δ (right). Cell extracts of four independent replicates were analysed by mass spectrometry. The fold change (log_2_) of *caj1*Δ versus WT (left), or *ubx2Δcaj1*Δ versus WT (middle) and *ubx2Δcaj1*Δ versus *ubx2Δ* (right)) is plotted against the p-value (-log_10_).

To study the global changes of *caj1*Δ and *ubx2*Δ *caj1*Δ, we performed a proteomic analysis of whole cell extracts. Notably, *caj1*Δ cells showed elevated levels of cytosolic chaperones like Hsp104, Hsp26, Sse1, Ssa3 and Ssa4 (Fig. 4e, left panel), which are typically increased upon proteotoxic stress ^64^. The parallel loss of Caj1 and Ubx2 leads to a strong increase in the levels of several chaperones compared to wild-type and the single deletion strains (Fig. 4e, middle and right panel). This observation is consistent with the finding that mitochondrial precursor proteins accumulate in these mutant cells, which in turn induces the expression of chaperones to cope with the proteotoxic stress ^29,32^. The levels of mitochondrial proteins including protein translocases and respiratory chain subunits were not or only mildly affected in *caj1*Δ and *ubx2Δ caj1Δ* cells, excluding indirect effects (Extended Data Fig. 3e-g). We conclude that the parallel loss of Caj1 and Ubx2 has a synergistic effect on precursor accumulation and cell growth.

### Caj1 cooperates with Hsp104 upon import stress

We wondered how Caj1 promotes the removal of non-imported mitochondrial precursor proteins. Therefore, we investigated its interaction partners under normal and import stress conditions by affinity purification of GFP-tagged Caj1 followed by mass spectrometry. We treated the cells with or without CCCP to deplete the membrane potential and impair protein import. Upon treatment with CCCP, we detected an increased amounts of several TOM subunits and the AAA-ATPase Hsp104 in the elution after purification of _GFP_Caj1 (Fig. 5a,b). In contrast, the association of other cytosolic chaperones remained largely unaffected (Fig. 5b). We could confirm the increased co-purification of TOM subunits and Hsp104 with _GFP_Caj1 upon depletion of the membrane potential by immunoblotting (Fig. 5c). The co-purification of Hsp104 with _GFP_Caj1 was particularly interesting since Hsp104 associates with the MitoStores where mitochondrial precursor proteins are stored under import stress conditions ^46^, linking the J-domain protein to MitoStores.

**Figure 5.**
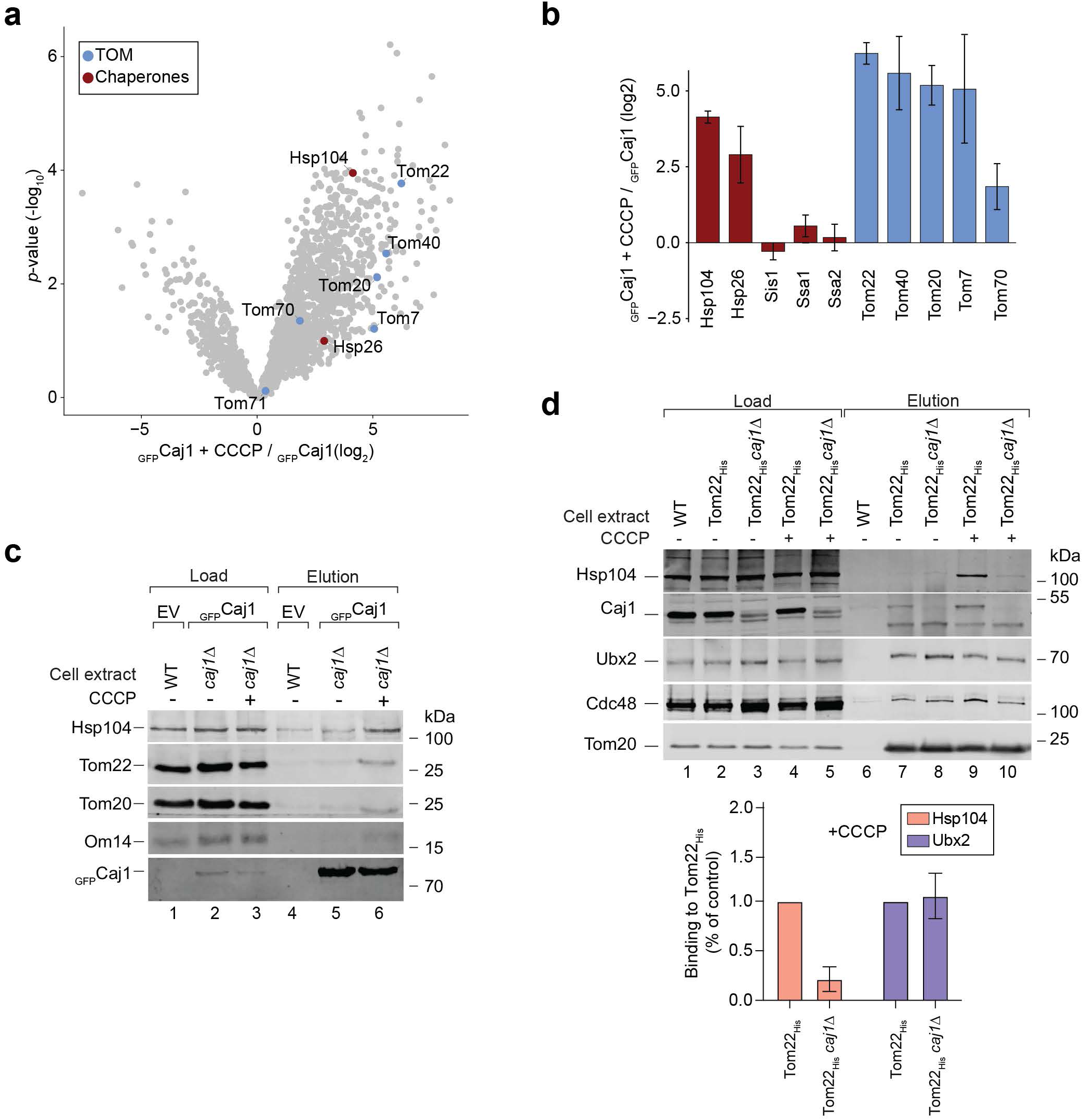
Caj1 recruits Hsp104 to the TOM complex under import stress. **(a)** Affinity purifications of _GFP_Caj1 from cells treated with or without CCCP were analysed by mass spectrometry. Elution fractions of four independent replicates were analysed. The fold change (log_2_) of _GFP_Caj1+CCCP versus _GFP_Caj1-CCCP is plotted against the p-value (-log_10_). **(b)** The mean difference of purified chaperones and TOM subunits purified in _GFP_Caj1 pulldown in the presence versus absence of CCCP (from (a)) are shown. Depicted are mean values of four independent replicates with their S.E.M.. **(c)** WT and _GFP_Caj1 cells were treated with or without CCCP subjected to affinity purification and analysed by immunoblotting with the indicated antisera. Load 0.3%; elution 100%. **(d)** Upper panel, WT and Tom22_His_ cells were treated with or without CCCP subjected to affinity purification and analysed by immunoblotting with the indicated antisera. Load 0.5%; elution 100%. Lower panel, Quantification of the co-purified Hsp104 and Ubx2 with Tom22_His_ *caj1Δ* in relation to Tom22_His_ in WT (control) in the presence of CCCP. Depicted are mean values of three independent experiments with their corresponding S:E.M..

MitoStores and other protein deposits have been reported to localize on the mitochondrial surface ^45,46,48,65^. Tom70 plays an important role in the import of aggregation-prone precursor proteins and the accumulation of protein condensates on the mitochondrial surface ^16,48^. Since Caj1 binds to Tom70, we asked whether Caj1 provides a physical link between the TOM complex and Hsp104. To test this possibility, we expressed His-tagged Tom22 in wild-type and *caj1*Δ cells and performed affinity purification with or without CCCP treatment. Excitingly, Hsp104 and Caj1 accumulated in the Tom22_His_ pulldown upon depletion of the membrane potential with CCCP (Fig. 5d, lane 9), whereas the binding of Ubx2 and Cdc48 to the TOM complex remained largely unaffected (Fig. 5d, lane 9). The CCCP-dependent co-purification of Hsp104 with Tom22_His_ was largely diminished in the absence of Caj1 (Fig. 5d, lane 10), whereas the association of Ubx2 and Cdc48 remain unaffected (Fig. 5d, lane 10). We conclude that Caj1 promote the localization of Hsp104 to the TOM complex when the membrane potential is depleted.

### Caj1 acts as holdase and supports chaperone-mediated protein disaggregation

We have found that Caj1 binds to Hsp104 that associates with protein deposits such as the MitoStores. To investigate potential chaperone activities of Caj1, we first tested a possible protein refolding activity of Caj1 using in vitro assays with purified proteins. We chemically denatured firefly luciferase using guanidine hydrochloride and then added Ssa1 together with its nucleotide exchange factor Sse1 and either Caj1, Sis1 or Ydj1 as a J-domain protein (Fig. 6a). While Sis1 and Ydj1 together with Ssa1/Sse1 could refold denatured luciferase as assessed by the regain of its enzymatic activity, addition of Caj1 had no effect (Fig. 6a, left panel). Alternatively, Caj1 may assist in the disaggregation and subsequent refolding of heat-aggregated luciferase. To test this, we subjected luciferase to 45 °C for 15 min and subsequently added Ssa1/Sse1 together with either Sis1, Ydj1 or Caj1. While both Sis1 and Ydj1 support disaggregation and refolding of heat-aggregated luciferase, Caj1 did not (Fig. 6a, right panel). We conclude that Caj1 cannot disaggregate and refold heat-aggregated luciferase together with Ssa1/Sse1 under the tested conditions. Next, we tested the ability of Caj1 to prevent protein aggregation. We subjected luciferase to a shorter and milder heat shock at 42 °C and observed that the presence of Caj1 in the reaction prevented the aggregation of luciferase (Fig. 6b). Furthermore, the presence of Caj1 during heat shock facilitated a more efficient disaggregation and refolding of luciferase by Ssa1/Sse1/Sis1 that were added after the heat treatment (Fig. 6c, left). The additional presence of Hsp104 strongly enhanced the disaggregation and refolding of luciferase (Fig. 6c, right). We conclude that Caj1 acts as a holdase and functionally cooperates with Ssa1/Sse1/Sis1 and Hsp104 supporting protein disaggregation.

**Figure 6.**
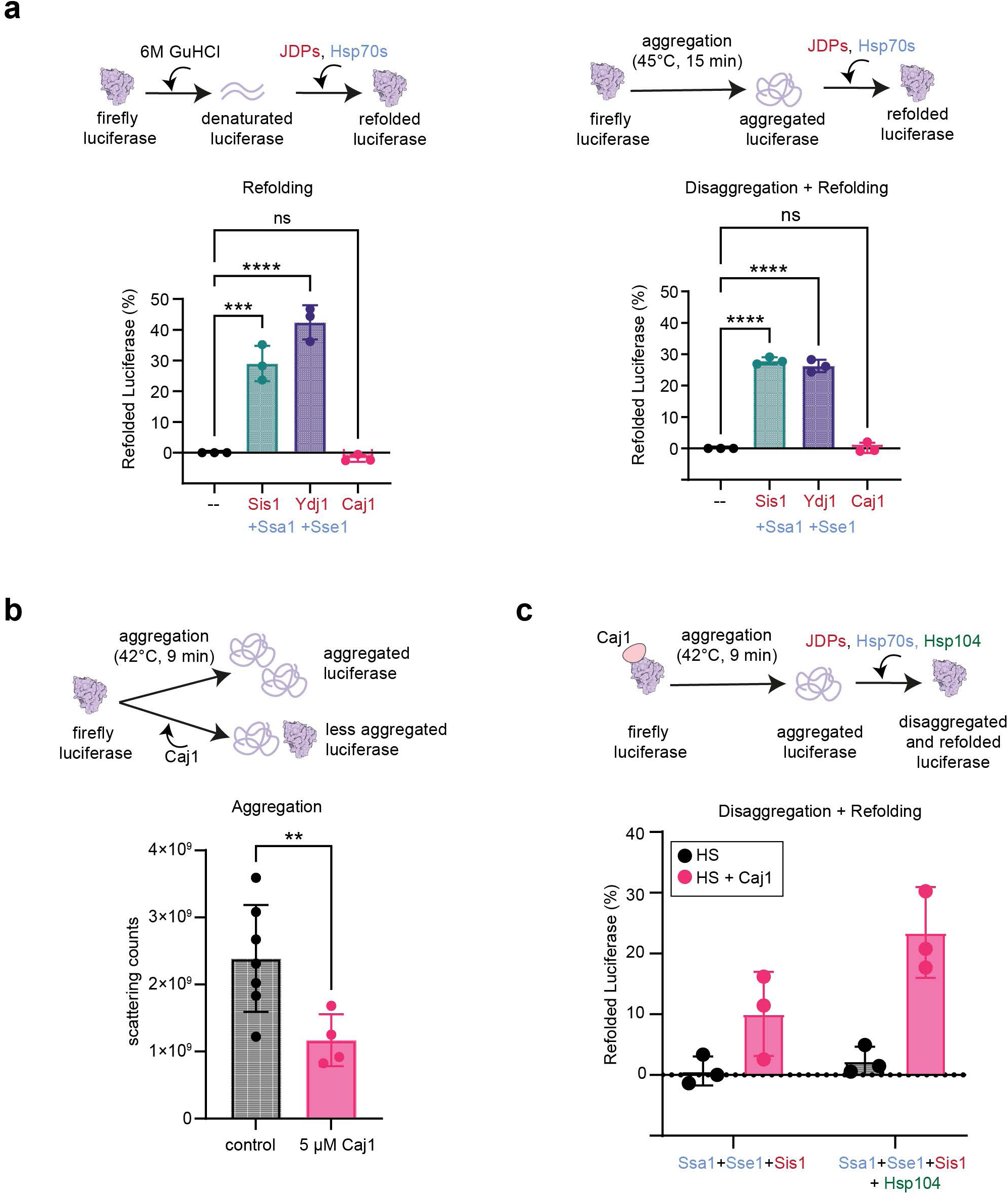
Caj1 functions as a holdase to promote refolding of client proteins. **(a)** Refolding of firefly luciferase after denaturing by either chemical denaturation with guanidine hydrochloride (left) or after heat shock at 45°C (right) in the presence of purified Ssa1, Sse1 and the indicated J-domain proteins was determined by measuring the activity of the refolded luciferase by luminescence spectroscopy. The mean values of three independent experiments with the standard deviation are shown. A one-way ANOVA was used for statistical analysis (****p ≤ 0.0001; ***p ≤ 0.001; ns, not significant). **(b)** Analysis of the aggregation of luciferase at 42°C heat shock (HS) in the presence of absence of Caj1 by light scattering. The mean values of seven (control) and four (Caj1) independent experiments with the standard deviation are shown. Statistical significance was tested using Welch’s t test (p = 0.0079; **p ≤ 0.01) **(c)** Refolding of heat-aggregated firefly luciferase by chaperones (Ssa1, Sse1, Sis1) without or with Hsp104 in the absence (grey) or presence of Caj1 (red). The activity of the refolded luciferase was determined by luminescence spectroscopy. The mean values of three independent experiments normalised to native functional luciferase with the standard deviation are shown. The statistical significance was tested using one-way ANOVA (**p ≤ 0.01; ns, not significant). **(d)** WT, *hsp104Δ*, *caj1*Δ and *hsp104Δ caj1*Δ were treated with cycloheximide (CHX) for the indicated time points. The protein levels were analysed by immunoblotting with the indicated antisera. p, precursor of mitochondrial proteins, m, mature form of mitochondrial proteins.

### Caj1 recruits Hsp104 to the MitoStores

We wondered how precursor proteins are transferred from the TOM complex to Caj1 and Hsp104. At the TOM complex, two main AAA-ATPases extract precursor proteins from the TOM complex: the outer membrane-anchored Msp1 and the cytosolic Cdc48 that is recruited via Ubx2 to the TOM complex ^37,38,40^. We overexpressed GFP-fused Atp1 in *msp1*Δ and *ubx2*Δ single and double mutant strains. Atp1_GFP_ accumulates at the TOM complex as seen by co-purification of Tom20 (Fig. 7a). However, the co-purification of Caj1 and Hsp104 was reduced to a similar extent in the absence of Msp1 or both Msp1 and Ubx2 (Fig. 7a, lanes 9 and 10), whereas loss of Ubx2 only mildly affected the association of the precursor protein with Hsp104 (Fig. 7a, lane 8). We conclude that precursor proteins extracted by Msp1 from the TOM complex are transferred to Caj1 and Hsp104.

**Figure 7.**
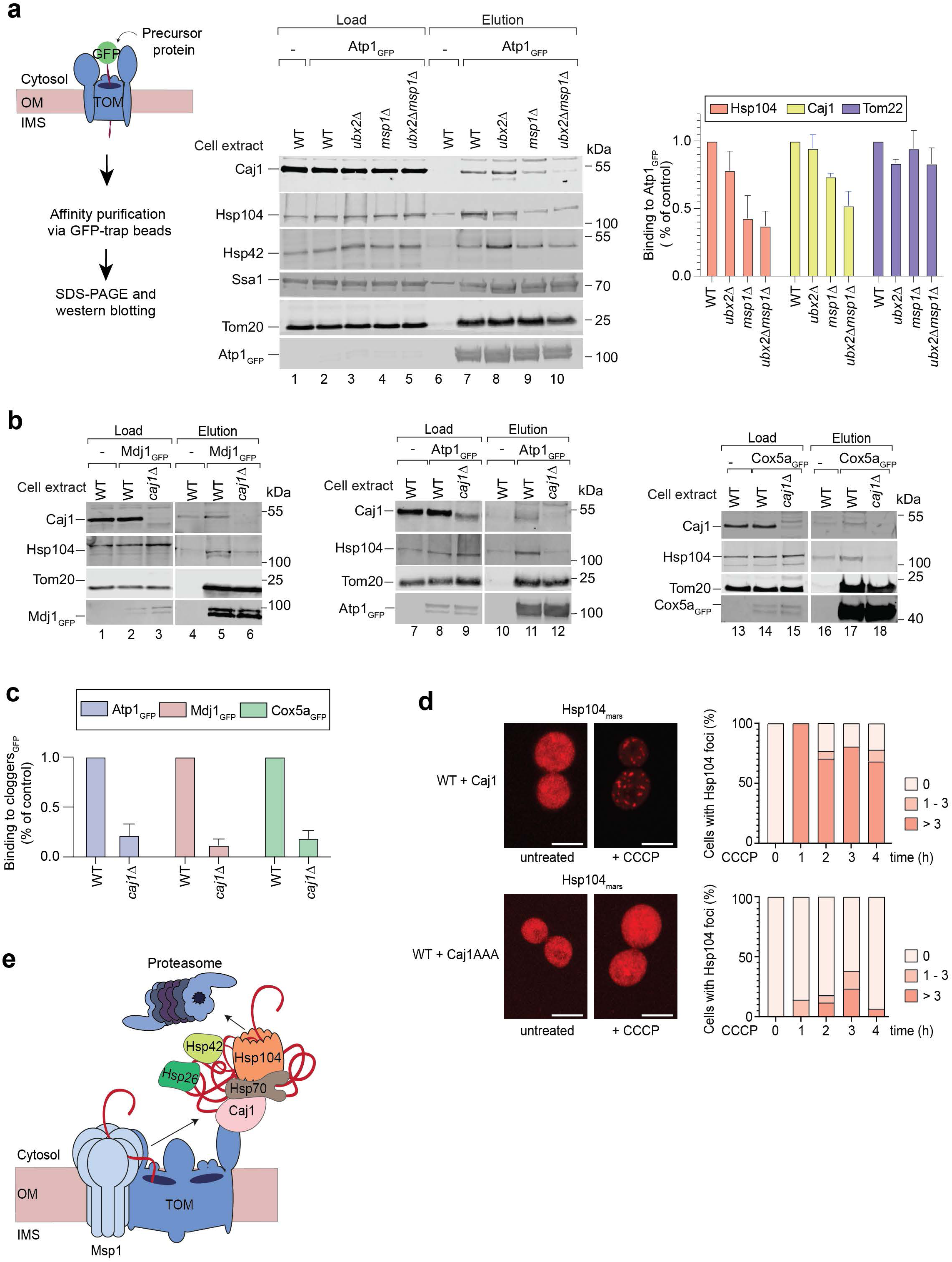
Caj1 promotes MitoStore formation. **(a)** Left panel, WT, *ubx2Δ*, *msp1Δ* and *ubx2Δ msp1Δ* expressing Atp1_GFP_ were subjected to affinity purification and analysed by immunoblotting with the indicated antisera. Load 0.3%; elution 100%. Right panel, quantification of the co-purification of Hsp104, Caj1 and Tom20 in the mutant cells compared to wild-type (control). Depicted are mean values of three independent experiments with their corresponding S.E.M.. **(b)** Wild-type (WT) and *caj1Δ* expressing Mdj1_GFP_, Cox5_GFP_ or Atp1_GFP_ were subjected to affinity purification and analysed by immunoblotting with the indicated antisera. Load 0.3%; elution 100%. **(c)** Quantification of co-purified Tom20 and Hsp104 from the pulldowns shown in (a). Depicted are mean values of four independent experiments of the amount of co-purified protein normalised to pulldown efficiency of the clogger with S.E.M.. **(d)** Super-resolution microscopy images of WT cells expressing either mNeonGreen fused Caj1 or Caj1AAA and Hsp104-mars. Scale bar is 5 µm. Cells were scored by manual counting of the foci and categorised as having 0, few (1-3) or many (>3) foci. **(e)** Model of the role of Caj1 in quality control of mitochondrial protein import.

We asked whether Caj1 promotes the transfer of precursor proteins to Hsp104-containing protein deposits. We selected three mitochondrial proteins (Mdj1, Cox5a and Atp1) that are either aggregation-prone or accumulate in the MitoStores ^46^. These proteins were fused C-terminally to GFP and overexpressed in wild-type or *caj1*Δ cells (Fig. 7b). All constructs accumulated at the TOM complex under the used conditions^1384038^. We found that Caj1 and Hsp104 co-purified with all tested precursor proteins (Fig. 7b). Excitingly, the co-purification of Hsp104 was strongly reduced in the absence of Caj1 (Fig. 7b,c), indicating that Caj1 transfers the extracted precursor proteins to Hsp104. To test this idea, we performed affinity purification of HA-tagged Hsp104 upon depletion of the membrane potential. Using mass spectrometry, we found that many presequence-containing proteins were enriched in the Hsp104_HA_ pulldown (Extended Data Fig. 5) ^46,66^. When we performed the same pulldown in the absence of Caj1, the binding of the mitochondrial precursor proteins was decreased (Extended Data Fig. 4). Finally, we wondered whether the role of Caj1 in the recruitment of Hsp104 to MitoStores depends on Hsp70. Therefore, we studied the formation of Hsp104-containing protein deposits in yeast cells expressing Caj1 or Caj1_AAA_ variants by fluorescence microscopy using mars-fused Hsp104. Upon CCCP treatment, Hsp104 forms foci in wild-type cells (Fig. 7d). Interestingly, the expression of the Caj1AAA variant impairs the localization of Hsp104 to protein deposits (Fig. 7d), indicating a dominant-negative effect of this mutant since endogenous Caj1 is present. We conclude that the interaction of Caj1 with Hsp70 is required to transfer precursor proteins from the TOM complex to Hsp104-containing MitoStores.

## DISCUSSION

Import stress and impaired proteasomal activity lead to an accumulation of precursor proteins in protein aggregates, termed MitoStores ^45,46^. How the precursor proteins are transferred from the TOM complex into these protein deposits remained unknown. We report here that the J-domain protein Caj1 interacts with TOM receptors and Hsp104 when protein import into mitochondria is impaired. Thereby, the J-domain protein facilitates the transfer of precursor proteins that have been extracted from the TOM complex by quality control factors to Hsp104. Caj1 cooperates with Hsp70 to promote the binding of Hsp104 to extracted precursor proteins at the TOM complex and thereby links extraction and sequestration of mitochondrial precursor proteins (Fig. 7e).

Two AAA-ATPases extract translocation-stalled mitochondrial precursor proteins from the TOM complex: Msp1 and the Ubx2-recruited Cdc48 ^37,38^. The double deletion of Msp1 and Ubx2 displays a strong synthetic growth defect ^37,40^ and largely blocked binding of precursor proteins to Caj1. Particularly, loss of Msp1 affects the transfer of precursor proteins to Caj1 and Hsp104, while the absence of Ubx2 only mildly affects this step. The *caj1Δ msp1Δ* deletion strain did not display a synthetic growth defect, indicating that both factors may function in the same pathway. In the absence of Msp1, Ubx2-Cdc48 could partially compensate ^40^. In contrast, the growth of *caj1Δ ubx2Δ* is strongly affected, similar to the growth of the *msp1Δ ubx2Δ* strain ^37,40^. We suggest that particularly precursor proteins extracted by Msp1 are transferred via Caj1 to the MitoStores.

Mitochondrial precursor proteins are imported in a largely unfolded conformation. About 60% of these proteins contain a cleavable presequence ^67^. Impaired removal of the presequence renders the precursor proteins aggregation-prone ^68^. Therefore, accumulation of non-imported precursor proteins affects cellular proteostasis and induces stress responses ^33,34,36^. To minimize the proteotoxic stress, the presequence-containing precursor proteins can be sequestered in protein deposits ^46,66^. The small heatshock protein Hsp42 mediates the assembly of such protein deposits, while Hsp26 binds to aggregated proteins supporting the disaggregation by chaperones of the Hsp70 system and Hsp104 ^49,50,52,69,70^. We identified a substrate-binding domain within the X-domain of Caj1, that binds to hydrophobic regions of mitochondrial precursor proteins. Similar to sequestrases like Hsp42 ^69,70^, Caj1 displays holdase activity in vitro and its co-aggregation with substrates promotes efficient disaggregation after stress has ceased. Thus, Caj1 plays a dual role in precursor quality control. Through substrate binding it prevents precursor proteins from undergoing spurious interactions through exposed hydrophobic residues and it supports ordered sequestration into MitoStores. The absence of Hsp104-containing protein foci in the presence of the inactive Caj1 mutant revealed that Caj1 cooperates with Hsp70 in the recruitment of Hsp104. Our data demonstrate that Caj1 is crucial for efficient Hsp70-dependent Hsp104 loading onto MitoStores, allowing disaggregation and degradation of precursor proteins. Importantly, Caj1 localizes MitoStore formation and disaggregation spatially to the TOM complex, ensuring direct handover of precursor proteins that fail to be imported. It was suggested that MitoStores serve as temporary storage site for precursor proteins during import stress and impaired proteasomal activity, which can be disaggregated and imported when mitochondrial import is restored ^46^. Tom70 is important for the association of protein deposits with the mitochondrial surface and for import of aggregation-prone proteins ^48,71^. It is conceivable that the ability of Caj1 to interact with MitoStores and TOM receptors may also support import of disaggregated proteins, which however remains to be established.

In summary, Caj1 is a central modulator of MitoStore formation at the TOM complex. It links Hsp104 of the MitoStores to the TOM complex to facilitate the transfer of non-imported precursor proteins from the TOM complex to protein deposits. Thereby, Caj1 protects the cell from the disordered accumulation of non-imported proteotoxic precursor proteins.

## MATERIALS AND METHODS

### Yeast and growth conditions

The used yeast strains were derived from *S. cerevisiae* BY4741 and YPH499 (Supplemental Table 6). The open reading frames of *CAJ1*, *XDJ1*, *DJP1*, *UBX2, PAM17* and *HSP104* in the BY4741 background were replaced by introduction of a kanMX4, kanMX6, natNT2, hphNT1 or HIS3MX6 selection marker as indicated. The strains were verified by PCR and by the missing immunosignal in cellular lysate for Caj1, Djp1, Xdj1, Pam17, Hsp104 and Ubx2, respectively. *TOM40 and TOM70* were chromosomally fused with a triple HA-tag in different mutant strains as described ^37^. TurboID was cloned into a pym28 vector for chromosomally tagging of *TOM70.* The open reading frames of *COX5a*, *MDJ1* and *ATP1* were integrated into a p415 plasmid to fuse them to GFP ^40^ (Supplemental Table 7). The expression is under control of the GAL1 promoter, allowing a strong expression of all constructs in yeast. Yeast strains were grown YP medium (1% (w/v) yeast extract and 2% (w/v) bacto peptone) containing 2% (w/v) glucose or 3% (w/v) glycerol at 24-30 °C. In case yeast cells were transformed with a plasmid, cells were grown on selective medium (0,67% (w/v) yeast nitrogen base, 0,07% (w/v) amino acid mixture lacking uracil or leucine or both) containing 2% (w/v) glucose as carbon source. For expression of plasmid-encoded precursor proteins under the control of the GAL promoter, cells were grown in selective medium containing 2% (w/v) raffinose as carbon source till they reached the exponential growth phase. Expression by the *GAL1* promoter was induced by addition of 2% (w/v) galactose to the growth medium.

### Preparation of cell extracts

To prepare whole cell extract, we used post-alkaline extraction as described ^72^. Cells were harvested (2,500*g*, 5 min, 20 °C) and resuspended in 0.2 M NaOH. Following 5 min incubation on ice, cells were collected (17,000*g*, 1 min, 4 °C) and resuspended in HU sample buffer (8 M urea, 5% (w/v) SDS, 1 mM ethylenediaminetetraacetic acid (EDTA), 100 mM DTT, 0.025% (w/v) bromophenol blue and 200 mM Tris-HCl pH 6.8). After incubating the samples for 10 min at 65 °C, proteins were analysed by SDS–PAGE and immunoblotting.

### Isolation of mitochondria

Mitochondria were isolated by differential centrifugation ^73^. Cells were harvested (3,000*g*, 8 min, 20 °C) and washed with ddH_2_O (3,000*g*, 5 min, 20 °C). To soften the cell wall, cells were treated with DTT buffer (10 mM DTT, 100 mM Tris-H_2_SO_4_ pH 9.4) for 30 min at 30°C. Cells were re-isolated (3,000*g*, 5 min, 22°C) and incubated with zymolyase in zymolyase buffer (1.2 M sorbitol, 20 mM KP_i_ pH 7.4) at 30°C to digest the cell wall. The resulting spheroplasts were pelleted again (5 min, 3,000*g*, 22 °C) and washed with zymolyase buffer (3,000*g*, 5 min, 20 °C). The obtained pellet was resuspended in ice-cold homogenization buffer (0.6 M sorbitol, 0.2% (w/v) BSA, 1 mM EDTA, 10 mM Tris-HCl pH 7.4, 1 mM phenylmethylsulfonylfluoride (PMSF)) and cells were ruptured by homogenization. Insoluble material was separated twice via centrifugation (3,000*g*, 5 min, 4 °C). Mitochondrial pellet was isolated by centrifugation (17,000*g*, 10 min, 4 °C) and resuspended in SEM buffer (250 mM sucrose, 1mM EDTA, 10 mM MOPS-KOH pH 7.2). Bradford assay was performed to assess the protein concentration. Protein concentrations were adjusted to 10 mg/ml and aliquots were shock frozen in liquid nitrogen and stored at −80 °C until further use.

### Analysis of mitochondrial protein complexes

Blue native electrophoresis was used to investigate mitochondrial protein complexes ^74^. Isolated mitochondria were pelleted (17,000*g*, 10 min, 4 °C) and incubated for 20 min on ice in lysis buffer (20 mM Tris-HCl pH 7.4, 0.1 mM EDTA pH 8.0, 50 mM NaCl, 10% (v/v) glycerol, 1 mM PMSF) containing 1% (w/v) digitonin. After removal of insoluble material (17,000*g,* 10 min, 4 °C), blue native loading dye was added to the supernatants. The samples were subjected to blue native electrophoresis to separate protein complexes ^73^.

### Generation of semi-intact cells

Semi-intact cells were prepared following a published procedure ^27^. Cells were incubated in SP1 buffer (10 mM DTT, 100 mM Tris) for 10 min at 30 °C. Following centrifugation (1,000*g*, 5 min, 20 °C), the pellets where resuspended in SP2 buffer (0.6 M sorbitol, 1% (w/v) yeast extract, 2% (w/v) peptone, 0.2% (v/v) glucose, 50 mM KP_i_ pH 7.4, 2.4 mg zymolyase/100 OD) and incubated for 25 min at 30°C. After centrifugation (1,000*g*, 5 min, 20 °C), the resulting spheroplasts were incubated in SP3 buffer (0.7 M sorbitol, 1% (w/v) yeast extract, 2% (w/v) peptone, 0.2% (v/v) glucose) for 20 min and 30 °C. Spheroplasts were re-isolated and washed twice in permeabilization buffer (20 mM HEPES-KOH pH 6.8, 250 mM sorbitol, 150 mM KOAc, 0.5 mM EGTA 5 mM Mg(OAc)_2_). Aliquots were prepared and slowly frozen over liquid nitrogen for 30 min before being stored at −80 °C.

### Synthesis of radiolabelled proteins

pGEM4z plasmids containing the genetic information of Oxa1, *b_2_*DHFR, and *b_2_*ΔDHFR (Supplemental Table 7) were used as template for *in vitro* translation. TNT SP6 quick-coupled translation system (Promega) was used to produced proteins by coupled *in vitro* transcription and translation. The translation reaction was performed in the presence of [^35^S]methionine. Following the manufacturer’s recommendations, the reaction was carried out for 90 min at 30 °C and the reaction was stopped by adding 1.5 M sucrose and 0.1 M of cold L-methionine. The signal of radiolabelled proteins was confirmed via SDS-PAGE and autoradiography.

#### Import of radiolabelled proteins in semi-intact cells

For the import of ^35^S-labelled Oxa1, semi-intact cells were treated with reaction buffer (20 mM HEPES-KOH pH 6.8, 250 mM sorbitol, 150 mM KOAc, 5 mM Mg(OAc)_2_) containing 2 mM ATP, 2 mM NADH, 10 mM creatine phosphate and 100 µg/mL creatine kinase. Subsequently, ^35^S-labelled Oxa1 was added to the reaction. After 5 min incubation on ice, the import reaction was started by shifting the samples to 30 °C. The reaction was stopped by adding 20 µM CCCP and 2 mM PMSF. After centrifugation (17,000*g*, 5 min, 4 °C) the pellets were denatured for 10 min at 95 °C. The import of ^35^S-labelled Oxa1 was analysed via SDS-PAGE and autoradiography.

### Import of radiolabelled proteins in isolated mitochondria

Import of ^35^S-labelled *b_2_*-DHFR or *b_2_*Δ-DHFR into isolated mitochondria was performed according to published procedure ^73^. The protein import into isolated mitochondria was performed in import buffer (10 mM MOPS-KOH pH 7.2, 250 mM sucrose, 3% (w/v) BSA, 80 mM KCl, 5 mM MgCl_2_, 5 mM methionine and 2 mM KH_2_PO_4_) containing 2 mM ATP, 2 mM NADH, 5 mM creatin phosphate and 100 µg/ml creatine kinase. The import reaction was started by the addition of ^35^S-labelled *b_2_*-DHFR or *b_2_*Δ-DHFR. The import was performed at 25 °C and stopped by the addition of AVO mix (1 µM valinomycin, 20 µM oligomycin, 8 µM antimycin). After a centrifugation step (17,000*g*, 10 min, 4 °C), the pelleted mitochondria were washed once with SEM buffer and re-isolated (17,000*g*, 10 min, 4 °C). The import reactions were analysed via SDS-PAGE and autoradiography.

### Tom70-TurboID

To detect proteins in proximity of Tom70, Tom70 was C-terminally fused to the biotin ligase TurboID ^75^. Cells were first grown in YP media containing 3% (v/v) glycerol + 0.1% (w/v) glucose medium at 30 °C and then transferred into a fresh medium containing 50 µM biotin for overnight at 30 °C ^55^. Cells were harvested (2,500*g*, 10 min, 4 °C) and resuspended in RIPA buffer (50 mM Tris-HCl pH 7.5, 150 mM NaCl, 1.5 mM MgCl_2_, 1 mM EGTA, 0.5% (w/v) sodium deoxycholate, 1 mM DTT, 1 mM PMSF, 1x HALT protease inhibitor cocktail). Subsequently, cells were ruptured by homogenization using Retsch MM400 mill. Subsequently, samples were incubated in ice-cold RIPA buffer containing 0.4% (w/v) SDS, 1% (v/v) NP40, benzonase (Milllipore, >250 units) for 30 min, 4 °C, followed by 30 min at room temperature under constant rotation. Insoluble material was removed by centrifugation (10,000*g*, 5 min, 20 °C) and the supernatant was incubated with streptavidin beads (Cytiva) and incubated for 3 h at 4 °C. Subsequently, cells were washed with an access amount of RIPA-buffer and 50 mM NH_4_CO_3_ (pH 8.0). Proteins were eluted under denaturing conditions and analysed by mass spectrometry.

### Affinity purification of His-tagged proteins

Cells from an exponentially growing cultures were harvested (2,500*g*, 5 min, 20 °C). When indicated, exponentially grown cells were treated with 40 µM of CCCP for 1h at 30°C to deplete the membrane potential before pelleting the cells. Cells were resuspended in lysis buffer (20 mM Tris-HCl pH 7.4, 0.1 mM EDTA pH 8.0, 100 mM NaCl, 10% (v/v) glycerol, 1 mM PMSF, 1x HALT protease inhibitor cocktail) and ruptured using a Retsch MM400 mill. Subsequently, 1% (w/v) digitonin and 10 mM imidazole were added and the cells were lysed for 25 min at 4 °C under constant rotation. Insoluble material was removed by centrifugation (2,400*g*, 10 min, 4°C) and the supernatant was incubated with Ni-NTA affinity agarose matrix (Qiagen). After 1h 30 min of incubation at 4 °C, samples were washed with an excess amount of washing buffer (20 mM Tris-HCl pH 7.4, 0.1 mM EDTA pH 8.0, 100 mM NaCl, 10% (v/v) glycerol, 1 mM PMSF, 1x HALT protease inhibitor cocktail, 0.1% (w/v) digitonin) containing 40 mM imidazole. Bound proteins were eluted with elution buffer (20 mM Tris-HCl pH 7.4, 0.1 mM EDTA pH 8.0, 50 mM NaCl, 10% (v/v) glycerol, 1 mM PMSF, 1x HALT protease inhibitor cocktail, 0.1% (w/v) digitonin, 250 mM Imidazole) and analysed via SDS-PAGE and immunoblotting.

### Affinity purification of HA-tagged yeast proteins

Cells from exponentially grown cultures were harvested (2,500*g*, 5 min, 20 °C) and resuspended in lysis buffer and ruptured by homogenization using Retsch MM400 mill. For solubilisation, samples were incubated with 1% (w/v) digitonin in lysis buffer for 30 min, 4 °C, under constant rotation. Insoluble material was removed by centrifugation (2,400*g*, 10 min, 4 °C) and the supernatant was incubated for 2h with anti-HA beads (Roche) under constant rotation. After excessive washing with wash buffer, bound proteins were eluted with HU sample buffer (65 °C, 850 rpm, 10 min) and analysed via SDS-PAGE and immunoblotting or via mass spectrometry.

### Affinity purification of GFP-fused proteins

Cells of exponentially grown cultures were harvested (2,500*g*, 5 min, 20 °C). For affinity purification of GFP-tagged proteins, cells were first resuspended in lysis buffer and ruptured using a Retsch MM400 mill. For the solubilisation, samples were incubated with lysis buffer containing 0.5% (w/v) digitonin for 25 min, 4°C, under constant rotation. Insoluble material was removed by centrifugation (2,400*g*, 10 min, 4 °C) and the supernatant was incubated with anti-GFP beads (ChromoTek) for 1 h 30 min at 4 °C under constant rotation. Subsequently, samples were washed with an excess amount of washing buffer (20 mM Tris-HCl pH 7.4, 2 mM magnesium acetate, 100 mM NaCl, 1 mM PMSF, 1x HALT protease inhibitor cocktail, 0.1% (w/v) digitonin). Elution was performed with HU sample buffer (65 °C, 850 rpm, 10 min). Eluted proteins were analysed via SDS-PAGE and immunoblotting or via mass spectrometry.

### Protein stability assay

Cycloheximide chases were performed to assess the kinetic of degradation of precursor forms of several mitochondrial proteins ^37^. Cells were grown in full medium containing 2% (w/v) glucose at 30 °C until they reached the exponential growth phase.

Subsequently, 40 µM CCCP was added and the cultures were incubated for 1 h at 30 °C to accumulate mitochondrial precursor proteins. After incubation with CCCP, cells were resuspended in fresh media containing 2% (w/v) glucose and 100 µg/mL of cycloheximide. At specific time points samples were taken. Cells were collected (17,000*g*, 2 min, 4 °C) and resuspended in HU sample buffer (10 min, 850 rpm, 65 °C). Finally, samples were analysed via SDS-PAGE and immunoblotting.

### Recombinant expression and purification of GST-fused proteins

_GST_Caj1 or _GST_Xdj1 were recombinantly expressed and purified as described ^26^. Expression of GST-tagged Caj1 or Xdj1 in *E. coli* (BL21) was induced with 1 mM IPTG for 4 h at 37 °C. Cells were harvested (4,000*g*, 15 min, 20 °C) and washed once with H_2_O. Cells were resuspended in lysis buffer (40 mM Tris-HCl pH 7.5, 150 mM NaCl, 10 % (v/v) glycerol, 5 mM DTT, 1x HALT protease inhibitor cocktail) and lysed by sonification (Branson Sonifier). After sonification 0.05 % (v/v) Triton-X100 was added. Insoluble material was removed by centrifugation (12,000*g*, 45 min 4 °C). The supernatant was incubated with glutathione Sepharose (Pierce) for 2h rotating at 4°C. Unbound material was removed by washing with lysis buffer, followed by washing with wash buffer (40 mM Tris-HCl pH 7.5, 450 mM NaCl, 10% (v/v) glycerol, 5 mM DTT, 0.01% (v/v) Triton-X100). Bound protein was eluted three times with elution buffer (40 mM Tris-HCl pH 8, 150 mM NaCl, 10 % (v/v) glycerol, 5 mM DTT, 10 mg/mL reduced glutathione) and dialysed in PBS (137 mM NaCl, 2.7 mM KCl, 10 mM Na_2_HPO_4_,1.8 mM KH_2_PO_4_) with 10 % (v/v) glycerol and 5 mM DTT.

### Binding of ^35^S-labelled precursor proteins to Xdj1 and Caj1

Purified glutathione-S-transferase (GST), _GST_Caj1 or _GST_Xdj1 proteins were coupled in GST buffer (50 mM Tris-HCL pH 7.4, 150 mM NaCl, 0.025% (v/v) Triton X-100) to glutathione sepharose (Pierce) for 1 h at 4 °C. The beads were washed with GST-buffer to remove unbound proteins. Subsequently, ^35^S-labelled *b_2_*-DHFR or *b_2_*Δ-DHFR precursor proteins were incubated with glutathione Sepharose coated with either _GST_Caj1, _GST_Xdj1 or free GST. Binding was allowed for 1 h at 4 °C under constant rotation. Samples were washed to remove unbound material and bound proteins were eluted with 10 mg/mL reduced glutathione for 10 min. Proteins were analysed via SDS-PAGE and autoradiography.

### Ggc1 interaction studies

The mitochondrial GDP/GTP carrier fused with a C-terminal His-tag was coupled to Ni-NTA beads under denaturing conditions in the presence of 4M guanidine-HCl, 50 mMTris-HCl pH 7.4, 150 mM NaCl. The denaturant guanidine-HCl was replaced in a stepwise manner with a final buffer consisting of 50 mM Tris-HCl pH 7.4, 150 mM NaCl. A three-fold molar excess of Caj1 was loaded twice onto the Ggc1-covered affinity matrix. The column was washed twice with 50 mM Tris-HCl pH 7.4, 150 mM NaCl, once without imidazole and the second time with the same buffer containing additionally 15 mM imidazole. The Ggc1-bound Caj1 was eluted with 50 mM Tris-HCl pH 7.4, 150 mM NaCl, 300 mM imidazole and studied by SDS-PAGE.

### Recombinant expression of chaperones

The expression and purification of Ydj1 and Sis1 were carried out as described previously ^70^. Recombinant His-tagged Caj1 and the mutant variants Caj1_Δ1-79_, Caj1_H34Q_, Caj1_H38Q_ were expressed in *Escherichia coli* salt-inducible BL21 strain. The bacteria were grown in 2YTON medium (16 g/l tryptone and 10 g/l yeast extract) supplemented with 2 mM MgSO_4_ at 37 °C until the cultured reached an OD_600_ of 0.5 – 0.7. Subsequently, the expression was induced by addition of 1 mM (final concentration) IPTG and 5 g/l NaCl for 3 h at 30 °C. The cells were harvested (4,000*g*, 30 min, room temperature) and the cell pellet was resuspended in lysis buffer (50 mM HEPES-KOH pH 8, 750 mM KCl, 10% (v/v) glycerol, 5 mM β-mercaptoethanol, 1 mM PMSF, complete protease inhibitor, DNase I). The cells were opened by sonication for 10 min at 70% power (10 s active, 20 s pause). The lysate was cleared by ultracentrifugation (16,000*g*, 4 °C, 40 min). The supernatant was incubated with equilibrated Ni-NTA agarose beads under constant rotation for 1 h at 4 °C. The beads were washed with an excess volume of lysis buffer and wash buffer (50 mM HEPES-KOH pH 8, 500 mM KCl, 10% (v/v) glycerol, 50 mM imidazole, 5 mM β-mercaptoethanol). Afterwards, bound proteins were eluted with 500 mM imidazole in wash buffer. The fractions were pooled and dialysed against 50 mM HEPES-KOH pH 8, 300 mM KCl, 10% (v/v) glycerol, 1 mM DTT for 30 min before adding 2 mM EDTA and TEV protease to cleave off the His-tag at 4 °C overnight. Samples were incubated with Ni-NTA to remove non-cleaved Caj1 as well as TEV protease. The flow through was concentrated, aliquoted, flash frozen in liquid nitrogen and stored at −80 °C until use.

His-SUMO-tagged Ssa1 and Sse1 were expressed at 20°C overnight after induction with 1 mM IPTG. The proteins were purified following the protocol described above with the following modifications. The bacteria were lysed in LWB150 buffer (40 mM HEPES pH 7.4, 150 mM KCl, 5 mM MgCl_2_, 5% (v/v) glycerol, 10 mM β-mercaptoethanol) containing DNase1, 1 mM PMSF and complete protease inhibitor. The Ni-NTA agarose beads were washed with an excess of LWB150, followed by washing steps with LWB150 supplemented with 1 mM ATP. Ssa1 and Sse1 were eluted with LWB150 containing 250 mM imidazole. _His_Ulp1 was used to cleave the His-SUMO-tag, to obtain untagged Ssa1 and Sse1. Recombinant His-tagged Hsp104 was expressed over night at 16°C, lysed in LEW buffer (50 mM NaH_2_PO_4_ pH 8, 300 mM NaCl, 5 mM β-mercaptoethanol) with added DNAse1 and 1 mM PMSF and complete protease inhibitor. The Ni-NTA agarose beads were washed with LEW and eluted in LEW buffer containing 250 mM imidazole. The protein was further purified using a Superdex 200 column in buffer containing 25 mM HEPES-KOH pH 7.8, 50 mM KCl, 10 mM MgCl_2_ and 2 mM DTT.

### Hsp70 ATPase assay

The assay was adapted from previous protocols ^76^. Protein samples were prepared in duplicates of 50 μl containing 6 μM Ssa1 and 1.6 μM of the respective J-domain protein in reaction buffer (50 mM HEPES-KOH pH 7.4, 100 mM KCl, 5 mM MgCl_2_, 0,02% (v/v) Triton X-100). One of the duplicates was subjected to 85 °C for 15 min as control for ATPase activity to determine the presence of free phosphate (HS samples). ATP was added to a final concentration of 1 mM to start the ATPase reaction. After 1 h at room temperature, 160 μl of green malachite reaction solution (2:1:3 dilution of 0.082% (w/v) green malachite, 5.7% (w/v) ammonium heptamolybdate tetrahydrate (in 6 M HCl) and water) and 20 μl of 34% (w/v) sodium citrate dihydrate was added. Absorbance of the phosphate-complex was measured at 650 nm in a plate reader (Infinite F200 PRO, Tecan) to measure the final concentration of free phosphate produced in the ATPase reaction. Phosphate concentrations of HS samples were subtracted and resulting values were normalised to the sample containing Ssa1 and no J-domain proteins as 100%.

### Luciferase refolding and disaggregation assays

The disaggregation and refolding assays were adapted from previous protocols ^77,78^. Briefly, to assay refolding 75 nM luciferase was denatured in 6 M urea for 20 min at 30 °C and diluted to 1 nM final concentration into the samples. To assay disaggregation and refolding, 3 nM luciferase was subjected to 45°C for 15 min, cooled to room temperature and added into the samples for 1 nM final concentration. Buffer experiments were performed in 50 mM HEPES-KOH pH 7.4, 100 mM KCl, 5 mM MgCl_2_, 1 mM DTT and 10 μM BSA. Combinations of 6 μM Ssa1, 1.6 μM of the respective J-domain protein and 0.5 μM of Sse1 were added together with 3.5 μM pyruvate kinase, 3 mM phosphoenol-pyruvate and 1 mM ATP as ATP regeneration system. At several timepoints after the addition of luciferase, each sample was analysed in opaque 96-well plates by addition of assay buffer (25 mM glycylglycine, 100 mM KCl, 15 mM MgCl_2_, 5 mM ATP) and 0.25 mM luciferin. Luminescence was recorded and analysed as the percentage of the luminescence of 1 nM native luciferase in the same buffer.

### Determination of affinity of Caj1 to Hsp70

Spectral shift of fluorescently labelled proteins was used to determine binding affinity of Caj1 to Ssa1. 40 nM of fluorescently labelled Caj1 or Caj1_H34Q_ were incubated for 20 to 30 min with a dilution series of 10^−5^ to 10^−9^ M Ssa1 and spectral shift of the Alexa 647 fluorescence tag was recorded using Monolith X (NanoTemper Technologies). The experiment was performed three times with three technical replicates each. Data was analysed by fitting a hill-equation to the dose-response curve using Prism10 by GraphPad Software Inc.

### Structural modelling and visualization

Alphafold3 models were created with Alphafold Server (www.alphafoldserver.com) ^79^. The figures depicting the protein structure models have been created with the structure visualisation program UCSF ChimeraX ^80–82^. AlphaFold Monomer2 model of Caj1 was visualised using Visual Molecular Dynamics ^83^.

### Protein constructs for NMR measurements and binding studies

For the *in vitro* studies, several protein constructs were designed. DNA sequences used to express the proteins were codon optimised for *E. coli* expression using the GenSmart Codon Optimization tool from https://www.genscript.com. The sequence of full length Caj1 was fused a C-terminal His_6_-tag extension and inserted into a pET-24a(+) plasmid (kanamycine resisntance). To remove the tag before the binding studies, the information for cleavage site for the Tobacco etch virus (TEV) protease (ENLYFQGLEHHHHHH) was added C-terminally to the protein sequence. The Caj1 point mutants (Caj1_XD1_: F88E, L106K, L110K; Caj1_XD2_: L110K, L271K, F318E; Caj1_XD3_: L271K, M281E, F318E) were generated by side-directed mutagenesis (Supplemental Table S7).

Full length Ggc1 with a C222S mutation and a non-cleavable C-terminal His_6_-tag was inserted into a pET-21a(+) expression vector encoding for ampicillin resistance, as reported previously ^84^.

For NMR studies, the cytosolic domain of Tom70 (Tom70_39-617_; termed Tom70_CD_) was fused with an N-terminal TEV protease-cleavable His_6_-tag extension (MGSSHHHHHHSSGENLYFQGHM) and inserted into a bacterial expression vector pET-28a(+) carrying kanamycin resistance. Similarly, the cytosolic domain of Tom20 (Tom20_37-183_; termed Tom20_CD_) as fused with a TEV protease-cleavable N-terminal His_6_-GB1-tag extension (MGHHHHHHPMKQ-GB1-GSGSGSENLYFQGHM) and inserted into a pET-GB1-TEV expression vector which encodes for kanamycin resistance. The cytosolic domain of Tom22 (Tom22_1-74_; termed Tom22_CD_) was fused with a C-terminal TEV-cleavable Gb1-His_6_-tag extension (LENLYFQGSGSGS-GB1-PMKQHHHHHHA) and inserted in a pET-47b(+)-TEV-GB1 expression vector carrying kanamycin resistance ^12^.

### Protein purification for NMR spectroscopy

Bacteria expressing Caj1 variants were resuspended in lysis buffer (20 mM Tris-HCl pH 8.0, 500 mM NaCl, 10 mM imidazole, 10% (v/v) glycerol, 5 mM β-mercaptoethanol, 1 tablet complete protease inhibitor) and broken by sonication (Qsonica Q700 sonicator 40% amplitude, 5 min total, 2 sec on, 8 sec off). The supernatant was separated from cell debris by centrifugation (46,000*g*, 45-60 min, 4 °C) and filtered through a 0.22 μm filter and incubated with 5 mL Ni-NTA) resin overnight in the cold room under gentle rotation. After that, the resin was washed on a gravity flow column with buffer A (20 mM Tris-HCl pH 8.0, 300 mM NaCl, 10% (v/v) glycerol, 5 mM β-mercaptoethanol) and wash buffer (20 mM Tris-HCl pH 8.0, 1 M NaCl, 30 mM imidazole, 10% (v/v) glycerol, 5 mM β-mercaptoethanol). Caj1 was eluted with buffer B (20 mM Tris-HCl pH 8.0, 150 mM NaCl, 300 mM imidazole, 5% (v/v) glycerol, 5 mM β-mercaptoethanol). The His_6_-tag was cleaved by addition of His_6_-tagged TEV protease during dialysis overnight at 4°C to 20 mM Tris-HCl pH 7.5, 150 mM NaCl, 0.5 mM EDTA, 1 mM DTT. Cleaved Caj1 was separated from the cleaved His6-tag, TEV protease and proteins that binds non-specifically to Ni-NTA beads by loading on Ni-NTA resin and collecting of the flow through. The sample was then dialysed to buffer C (20 mM Tris-HCl pH 7.0, 1.5 M (NH_4_)_2_SO_4_, 5 mM β-mercaptoethanol) and loaded on 5 mL HiTrap Butyl FF (Cytiva) hydrophobic interaction chromatography (HIC) column. Caj1 was eluted with a gradient elution of 50-80% buffer D (20 mM Tris-HCl pH 7.0, 5 mM β-mercaptoethanol) over 10 column volumes (CV). After that, monomeric Caj1 was separated from oligomeric assemblies by size exclusion chromatography (SEC), using a HiLoad 26/600 Superdex 200 pg column (Cytiva) in sample buffer (50 mM HEPES pH 7.4, 100 mM NaCl, 2 mM DTT). Purified protein was shock frozen with liquid nitrogen and stored at −70 °C until further use.

Ggc1 was purified under denaturing conditions as described ^85^. The cells were resuspended with 6 M guanidine-HCl at 4 °C overnight and purified in the same denaturing conditions by Ni-NTA and dialysis to remove imidazole.

Tom70_CD_, Tom20_CD_, and Tom22_CD_ were purified based on the protocol described ^12^. At OD_600_ 0.6-0.8, Tom70_CD_ was expressed overnight at 20 °C with 1 mM IPTG, while Tom20_CD_ and Tom22_CD_ were produced for 3-4 h at 30 °C and 37 °C, respectively, after induction with 0.75 mM IPTG. Cells were treated and sonicated as described above for Caj1 purification. After centrifugation, impurities were immediately separated by Ni-NTA affinity chromatography in buffer A. Washes were performed with buffer A containing 10 mM imidazole. The eluted fractions after addition of buffer B were dialysed overnight at 4 °C with His_6_-tagged TEV protease in 50 mM Tris-HCl pH 8.0, 50 mM NaCl, 2 mM DTT. Cleaved protein was separated from impurities by a second Ni-NTA affinity chromatography step as described above for Caj1. After that, Tom70_CD_ was further purified by anion exchange chromatography using a Resource Q column (Cytiva). Tom70_CD_ was eluted with a gradient elution of 0-30% elution buffer (50 mM Tris-HCl pH 7.5, 1 M NaCl, 2 mM DTT). The Tom70_CD_-containing elution fractions were concentrated and further purified by SEC with a HiLoad 26/600 Superdex 200 pg column (Cytiva) in sample buffer. Tom20_CD_ and Tom22_CD_ were directly purified by SEC with a HiLoad 26/600 Superdex 75 pg column (Cytiva) in sample buffer after the second Ni-NTA affinity chromatography step. The proteins were shock frozen and stored at −70 °C.

### Recombinant expression of isotopically labelled proteins

Isotopically labelled Caj1 was expressed analogously to unlabelled Caj1 in M9 minimal media. To label Caj1 on isoleucine residues (U-[^2^H,^12^C], Ileᵟ1-[^13^CH_3_]-Ileᵟ1 labelled Caj1), the cells were grown in D_2_O M9 minimal media containing ^2^H,^12^C glucose and ^15^NH_4_Cl. The isoleucines were labelled using the SLAM-Iδ1 kit from NMR-Bio (https://www.nmr-bio.com).

### NMR Spectroscopy

NMR spectra were recorded at 298 K in sample buffer (50 mM HEPES pH 7.4, 100 mM NaCl, 2 mM DTT. ^1^H-^13^C SOFAST-HMQC spectra were recorded of U-[^2^H,^12^C], Ileᵟ^1^-[^13^CH_3_]-labelled Caj1 in its apo state or in interaction with unlabelled Tom20_37-183_, Tom22_1-74_, and Tom70_39-617_. The peak positions were determined with CCPN (Vranken *et al.* 2005), and exported peak lists were further analysed with in-house written python scripts. Chemical-shift perturbations (CSP) were calculated from changes in peak positions in the spectra with interaction partner compare to those in the apo spectrum as 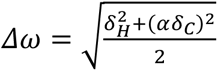, where δ_H_ and δ_C_ are the peak positions in the ^1^H and ^13^C dimensions, respectively (in ppm), and α is a weighting factor of 0.18. The standard deviation of the CSP values, indicated in the figure 1f, was calculated from all observed cross-peaks. Intensity ratios were calculated from the fitted peak intensities and normalized by the protein concentration and the number of scans used in the experiments. Error bars were calculated from the spectral noise level, determined as the standard deviation in a region without cross-peaks.

### Circular dichroism spectroscopy (CD spectroscopy)

CD spectra of purified wild-type Caj1 and point mutants (Caj1_XD1-3_) were measured of samples in a concentration range of 5-15 μM in a 1 mm path length quartz cuvette using a Jasco CD spectrophotometer between 200-260 nm. All CD spectra were measured at 25 °C. From the measured ellipticity (*θ_mdeg_*) the Mean Residue Ellipticity (*θ_MRE_*) was calculated as 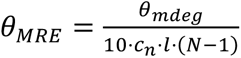, where *c_n_* is the molar concentration, *l* is the path length in cm and *N* is the sequence length.

### Design of precursor binding incompetent Caj1 mutants

The selection of mutation sites in the precursor binding pocket of Caj1 was based on Alphafold models of full length Caj1 with 100 residue fragments of Ggc1 (1-100, 101-200 and 201-300). Hydrophobic residues in the binding pocket of Caj1 were mutated to charged residues to destroy the hydrophobic pocket.

### Microscopy

Yeast cells were grown in SC-Leu or SC-Leu-Ura at 30 °C for at least two days with fresh medium every 24 h. For imaging, the cells were diluted to cells corresponding to 0.3 OD_600_ in fresh medium and grown for 2 h at 30 °C. The cells were harvested (18,400*g*, 30 seconds), resuspended in 20 µl growth medium and mounted on a slide prepared with an agarose pad. Imaging was performed with a Zeiss LSM980 (Axio Observer.Z1 / 7 with an I Plan Apochromat 63x/1.4 objective). Super-resolution was achieved using an Airyscan 2 detector array and Airyscan processing in Zen-blue software. Images were acquired as z-stacks of 0.15 µm height. For excitation of mNG 488 nm and for Mars 561 nm lasers were used. To investigate the mitochondrial morphology, cells expressing the plasmid Su9-Mars were grown in selective media containing 2% (w/v) glucose at 30°C. After reaching exponential phase, cells were harvested (2,500*g,* 2 min, 20 °C) and analysed via fluorescence microscopy using a Keyence BZ-X800 microscope. Fluorescence was excited at 488 nm for 100 to 300 ms, and emission was measured at 509 nm.

### In-gel digestion and SP3 peptide preparation for mass spectrometry

Pulldowns of _GFP_Caj1 and Tom70_HA_ were performed as described above and controlled by Western blotting. The samples were processed by in-gel digestion (IGD). Pulldown samples were separated by SDS-PAGE for 5 min, and excised gel pieces were washed with HPLC-grade water and 50% (v/v) acetonitrile for 10 min each at room temperature. For Coomassie-stained gel pieces, the acetonitrile wash was repeated until destaining was complete. Gel pieces were then dehydrated with 100% (v/v) acetonitrile for 10 min and dried for 15 min at 45 °C. Proteins were reduced in 20 mM DTT, 50 mM NH_4_CO_3_ at 55 °C for 30 min with agitation, briefly washed with 50 mM NH_4_CO_3_, and alkylated with 45 mM iodoacetamide or 40 mM acrylamide in NH_4_CO_3_ for 30 min at room temperature (in the dark for iodoacetamide). Gel pieces were washed with water, 50% (v/v) acetonitrile and 100% (v/v) acetonitrile, then dried for 15 min at 45 °C. Digestion was performed overnight at 37 °C and 600 rpm with 0.33 µg trypsin per gel piece in 50 mM NH_4_CO_3_ containing 10% (v/v) acetonitrile. Peptides were sequentially extracted with water (5 min), 50% (v/v) acetonitrile (5 min) and 100% (v/v) acetonitrile (10 min). Combined extracts were dried in a vacuum concentrator at 45 °C, resuspended in 1% (v/v) formic acid, sonicated for 3 min, and clarified by centrifugation. Approximately 1 µg peptides were used per LC-MS/MS analysis.

Tom70-TurboID samples and whole cell extracts were processed by single-pot solid-phase-enhanced sample preparation (SP3; ^86^). Proteins (10-20 µg) were reduced with 22 mM DTT for 30 min at 55 °C and 1,000 rpm, followed by alkylation with 42 mM iodoacetamide for 30 min at room temperature. A 1:1 mixture of hydrophilic and hydrophobic Sera-Mag SpeedBeads was added at a bead-to-protein ratio of 10:1 (w/w). Three volumes of 96% (v/v) ethanol were added, and protein binding proceeded for 5 min at 24 °C and 1,000 rpm. Beads were collected magnetically and washed three times with 80% (v/v) ethanol. On-bead digestion was performed in 100 µl 50 mM triethylammonium bicarbonate (TEAB) with trypsin at an enzyme-to-protein ratio of 1:25 (w/w) for 18 h at 37 °C and 1,000 rpm. Digests were centrifuged (14,000g, 1 min, 20 °C) and peptide-containing supernatants were recovered after magnetic separation, cleaned using C18 StageTips and dried in a SpeedVac. Peptides were resuspended in 1% (v/v) formic acid before LC-MS/MS; approximately 0.5 - 1 µg was injected per analysis.

### NanoLC-MS/MS and data acquisition

Peptides were separated on a self-packed C18 column (400 mm × 75 µm; 3 µm ReproSil-Pur 120 C18-AQ, Dr. Maisch), using an Ultimate 3000 RSLC system coupled to an Orbitrap Fusion Lumos mass spectrometer (Thermo Fisher Scientific). They were eluted using a 120 min analytical gradient from 5% to 35% (v/v) solvent B at 300 nl/min. Solvent B contained 90% (v/v) acetonitrile and 0.1% (v/v) formic acid.

Tom70-TurboID and Tom70-HA pulldown samples were analysed by data-dependent acquisition (DDA) using 90- and 120-min analytical gradients, respectively. Measurements were performed on an Orbitrap Fusion Lumos using higher-energy collisional dissociation with Orbitrap detection of fragment ions (HCD-OT). Both methods used a spray voltage of 1,900 V, an ion-transfer temperature of 300 °C and lock-mass calibration at m/z 445.12002. Full MS scans covered m/z 330-1,600 at resolutions of 120,000 and 60,000 for the 90- and 120-min methods, respectively. Precursors with charge states 2-7 were selected for HCD fragmentation at a normalized collision energy of 30%, using acquisition cycles of 2 and 3 s, respectively. MS2 spectra were acquired in the Orbitrap at resolutions of 7,500 or 15,000 for the 90-min method, depending on precursor intensity, and 15,000 for the 120-min method.

_GFP_Caj1 pulldown samples, together with whole-cell extracts and their corresponding controls, were analysed by data-independent acquisition (DIA). DIA acquisition on the Orbitrap Fusion Lumos used an ion-transfer temperature of 300 °C and lock-mass calibration at m/z 445.12002. MS1 scans covered m/z 330-1,400 at a resolution of 60,000, with an RF lens setting of 50%, a normalized AGC target of 100% and a maximum injection time of 50 ms. MS2 scans covered m/z 200-1,800 at a resolution of 30,000, using stepped HCD energies of 23, 28 and 33, a normalized AGC target of 1,000% and a maximum injection time of 54 ms. Variable, unscheduled DIA windows spanned precursor m/z 350-1,129 with widths of 11-52 m/z. Both scan types were recorded in profile mode.

### Protein identification and quantification of proteomic data sets

Proteomic data from whole cell extracts were processed with Spectronaut 18.7.240325.55695 (Biognosys AG, Schlieren, Switzerland) with default parameters. *Saccharomyces cerevisiae* sequences from the SwissProt part of Uniprot and a contaminants database [Hao] were used for library generation. Identifications were filtered at 1% q-value on all levels. All other DIA raw files were processed in Proteome Discoverer 3.2 using the CHIMERYS spectral library-free workflow. Searches were performed against the *Saccharomyces cerevisiae* UniProt proteome (release 18 June 2025) together with the above-mentioned contaminants database. Database searches used trypsin specificity with up to two missed cleavages. Cysteine carbamidomethylation was specified as a fixed modification and methionine oxidation as a variable modification. Identifications were filtered at 1% false discovery rate (FDR) at both peptide and protein levels, requiring a minimum of two peptides per protein group. Protein quantification was based on peptides specific to each protein group.

DDA raw files were processed using Proteome Discoverer 2.5 (Thermo Fisher Scientific) with Mascot database searching and Percolator validation. Spectra were searched against the same databases as above. The primary search used Trypsin/P specificity with up to two missed cleavages, precursor and fragment mass tolerances of 10 and 20 ppm, respectively, fixed cysteine propionamidation, and variable methionine oxidation. A secondary semi-tryptic search was applied to lower-confidence spectra. Identifications were filtered at 1% FDR (false discovery rate), and proteins supported by at least two peptides were retained. Label-free quantification used protein-group-specific precursor ion peak areas.

### Statistical analysis of proteomic data sets

Protein abundances were analysed in R (version 4.5.1), with median normalization applied to WCE datasets but not to pulldown datasets. Following log2 transformation, proteins with at least three valid values in one group were retained. Comparisons against WT were performed without normalization; comparisons between bait-containing groups were normalized to the bait. Missing values were imputed using a downshifted normal distribution (mean −1.8 SD; width 0.3 SD). Log2 fold changes were calculated from group means and two-sided Welch t-tests was used to calculate p-values. Volcano plots were generated using R. The lists for mitochondrial proteins were derived from published resources ^1^.

### Immunoblotting

For immunoblotting, gels were transferred onto a polyvinylidene fluoride (PVDF) membrane in blotting buffer (20% (v/v) ethanol, 20 mM Tris, 150 mM glycine and 0.02% (w/v) SDS) by semi-dry western blotting. After transfer, the membranes were re-activated in 100% (v/v) ethanol for 5 min, washed twice with TBS-T (20 mM Tris-HCl pH 7.4 and 12.5 mM NaCl, 0.1% (v/v) Tween) and blocked for 30 min in 5% (w/v) skimmed milk powder in TBS buffer. Afterwards, the membranes were washed once more with TBS-T buffer and incubated overnight with primary antibodies at 4°C under constant shaking. Lastly, after washing 3x with TBS-T, membranes were incubated for 1h at room temperature under constant shaking with secondary antibodies (anti-rabbit or anti-mouse) coupled to fluorescent labels (IRDye800CW or IRDye680RD). The signal was detected using Odyssey CLx infrared imaging system (Li-Cor) and the Image Studio software (Li-Cor). We used primary antisera that were raised in rabbits for the detection of the proteins (Supplementary Table 8). Specificities of the used antisera were controlled by the absence of immunosignals in cell extracts or isolated mitochondria from corresponding deletion strains. In case of essential genes, a size shift in cells expressing tagged variants of the proteins was used to confirm the immunosignal. Secondary antisera with fluorescence labels (IRDye800CW) were used to visualise the signals by using the Odyssey CLx infrared imaging system (Li-Cor). We indicated in the figures by separating white lanes when irrelevant bands have been digitally removed.

### Statistics and reproducibility

For statistical analysis GraphPad Prism (version 10) was used. When quantifying western blots, error bars depict standard error of the mean of at least three independent experiments. Quantification of ATPase activity and luciferase refolding were measured in triplicates, error bars depict standard deviation and statistical significance was determined using one-way ANOVA (***p ≤ 0.001; **p ≤ 0.01; ns not significant). Luciferase aggregation by light scattering was measure in four (wt) or seven (*caj1Δ*) independent replicates. Error bars depict standard deviation and statistical significance was determined using Welch’s t test (**p ≤ 0.01). Images of western blots, autoradiography and microscopy images show representative experiments of at least three independent experiments.

## Data and code availability

The mass spectrometry proteomics data have been deposited to the ProteomeXchange Consortium via the PRIDE repository. The datasets can be found under the identifier PXD088727 and 10.6019/PXD088727. Data are available via ProteomeXchange with the identifier PXD088727. During the review process, the deposited data can be accessed on the PRIDE webpage using the identifier and the Token VZMyY5hlJVvM. Further data supporting the reporting findings are in the Supplemental Information. Source data are provided with this paper. All other data supporting the findings of this study are available from the corresponding authors on reasonable request.

## ACKNOWLEDGEMENTS

Work in this study has also been performed in partial fulfilments of the requirements for the doctoral thesis of N.O., L.B., J.E. and S.M.. We thank Ralph Mahlberg, Hannah Scheuch, Gesa Schmidt, Jaqueline Schiessl and Beatrix Brummer for expert technical assistance. This study was supported by the Deutsche Forschungsgemeinschaft (DFG) (SFB 1218 B11 project ID 269925409, BE 4679/9-1 project ID 528247081, priority program SPP 2453 BE 4679/11-1 project ID 541555098, to T.B.; BE 4679/13-1 project number: 568735694; BR 6283/5-1 project ID 529716110, BR 6283/6-1 project ID 541596792, to F.d.B. KI 1988/9-1 to J.K.). J.K. acknowledges support from the EFRE Program Thüringen (2024 FGI 0004). The mass spectrometer of the Core Facility “Analytical Proteomics”, University of Bonn, was funded by the DFG (project ID 386936527).

## AUTHOR CONTRIBUTIONS

Author contributions: N.O., G.B., J.S., L.S., L.B., C.N., R.S., J.E., S.M., R.R., and E.S., performed the experiments and analysed the data together with A.M., J.M.H., P.S., T.B. J.K. and F.d.B.. T. B., J.K. and F.d.B. designed and supervised the project; T. B., F.d.B. and N.O. with help of G.B., J.S. and L.B. designed and prepared the figures. T.B., J.K., P.S. and F.d.B. wrote the manuscript; all authors discussed results from the experiments and commented on the manuscript.

## EXTENDED DATA FIGURE LEGENDS

**Extended Data Figure 1.**
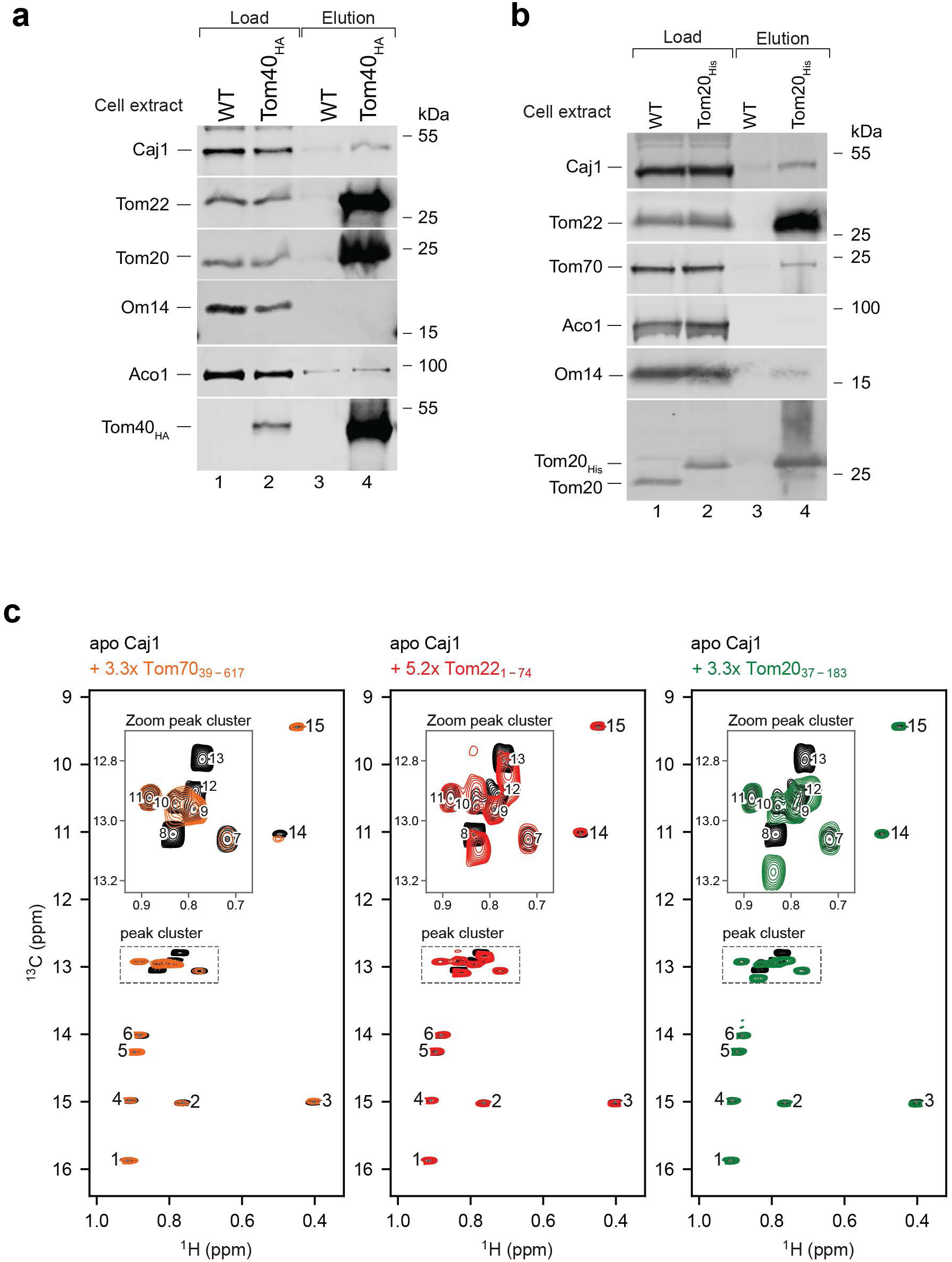
Caj1 interacts with the TOM complex. **(a)** – **(b)** WT and Tom40_HA_ (a) and Tom20_His_ (b) cells were subjected to affinity purification and analysed by immunoblotting with the indicated antisera. Load 0.3%; elution 100%.

**Extended Data Figure 2.**
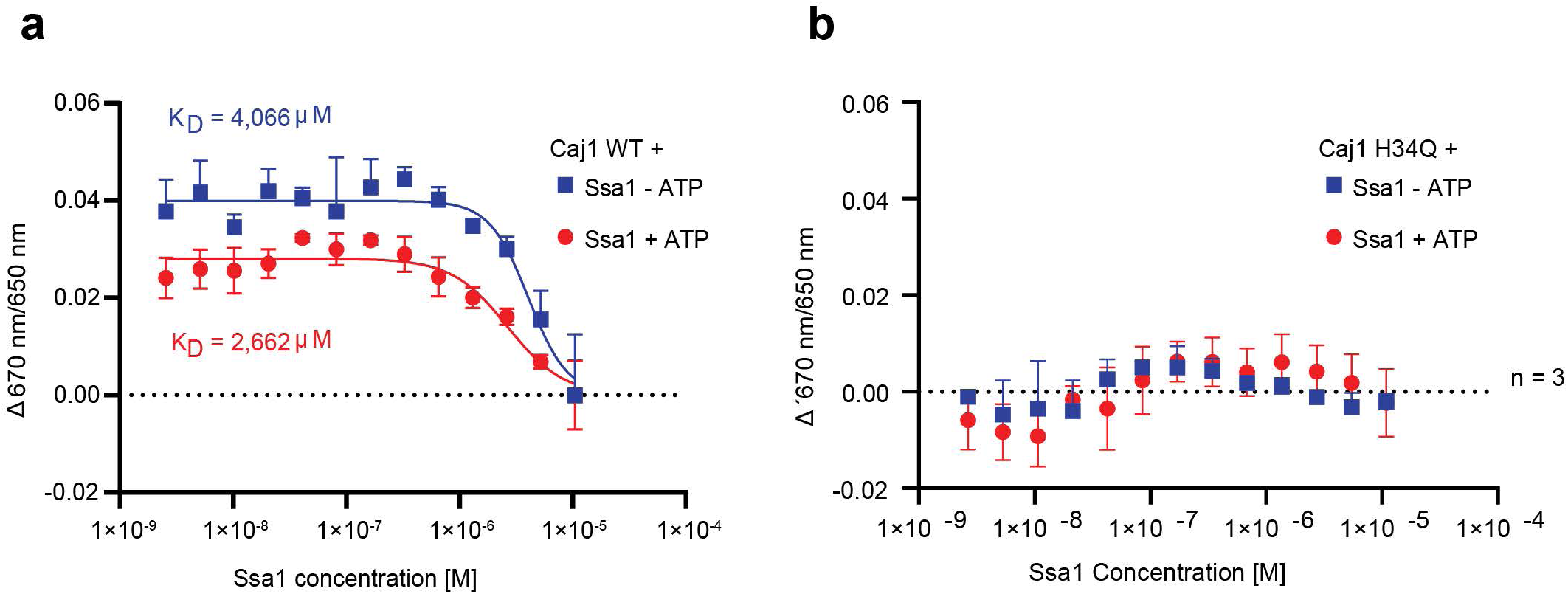
The HPD motif of Caj1 is critical for its interaction with Ssa1. **(a)** -**(b)** Spectral shift analyses between Caj1 wild-type (a) / Caj1 H34Q (b) and Ssa1 in the presence (red) and absence (blue) of ATP. Data was analysed by fitting a hill-equation to the dose-response curve with concentrations of Ssa1 ranging from 10^−9^ to 10^−5^ and 40 nM of Alexia 647 labelled Caj1. Left: In absence of ATP: KD = 4.066 µM, R^2^ = 0.8126 and in presence of ATP: KD = 2.662 µM, R^2^ = 0.8438.

**Extended Data Figure 3.**
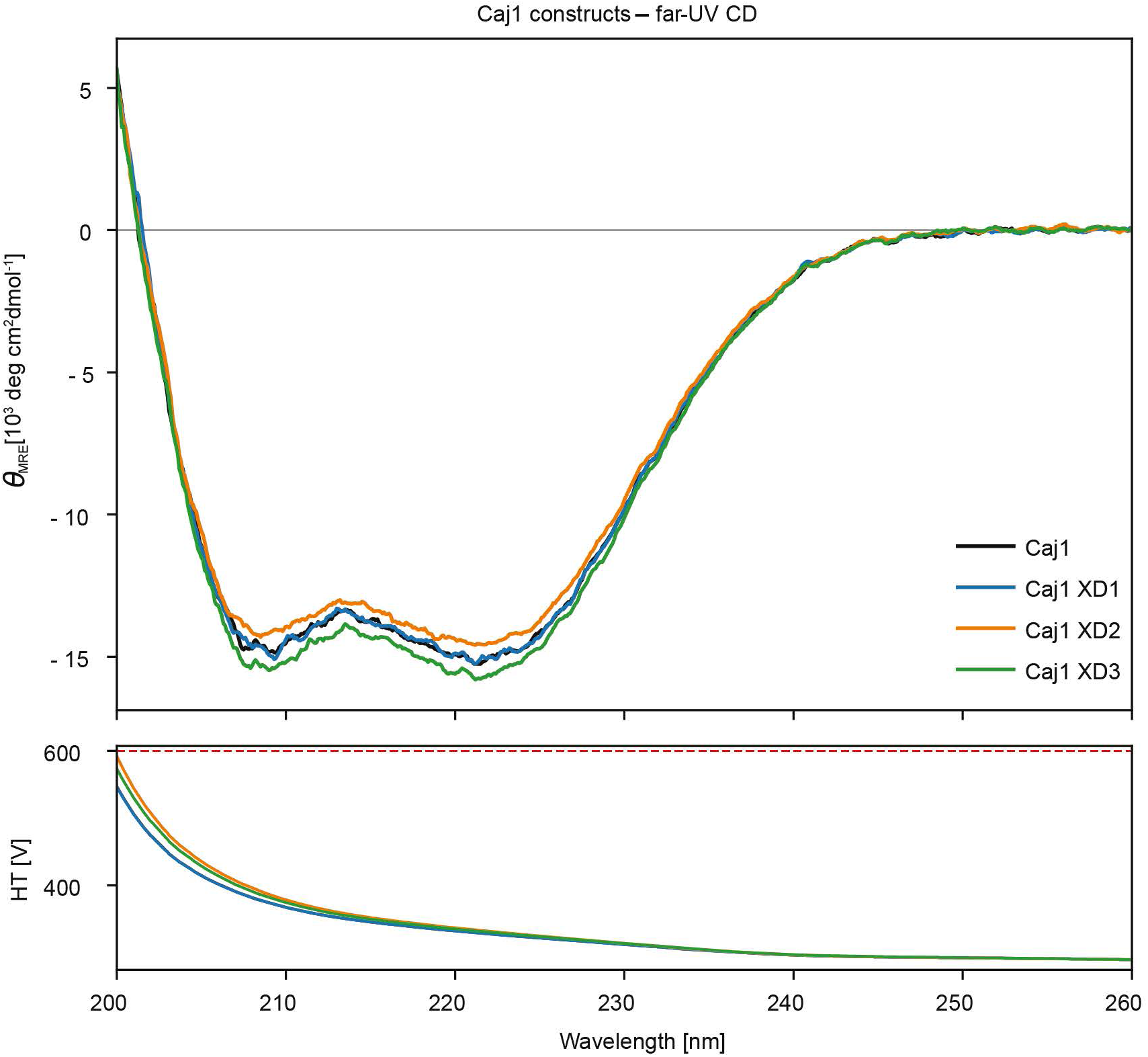
Structural analysis of Caj1 variants. CD spectra of purified Caj1 wild-type and Caj1 XD1-3 variants are shown.

**Extended Data Figure 4.**
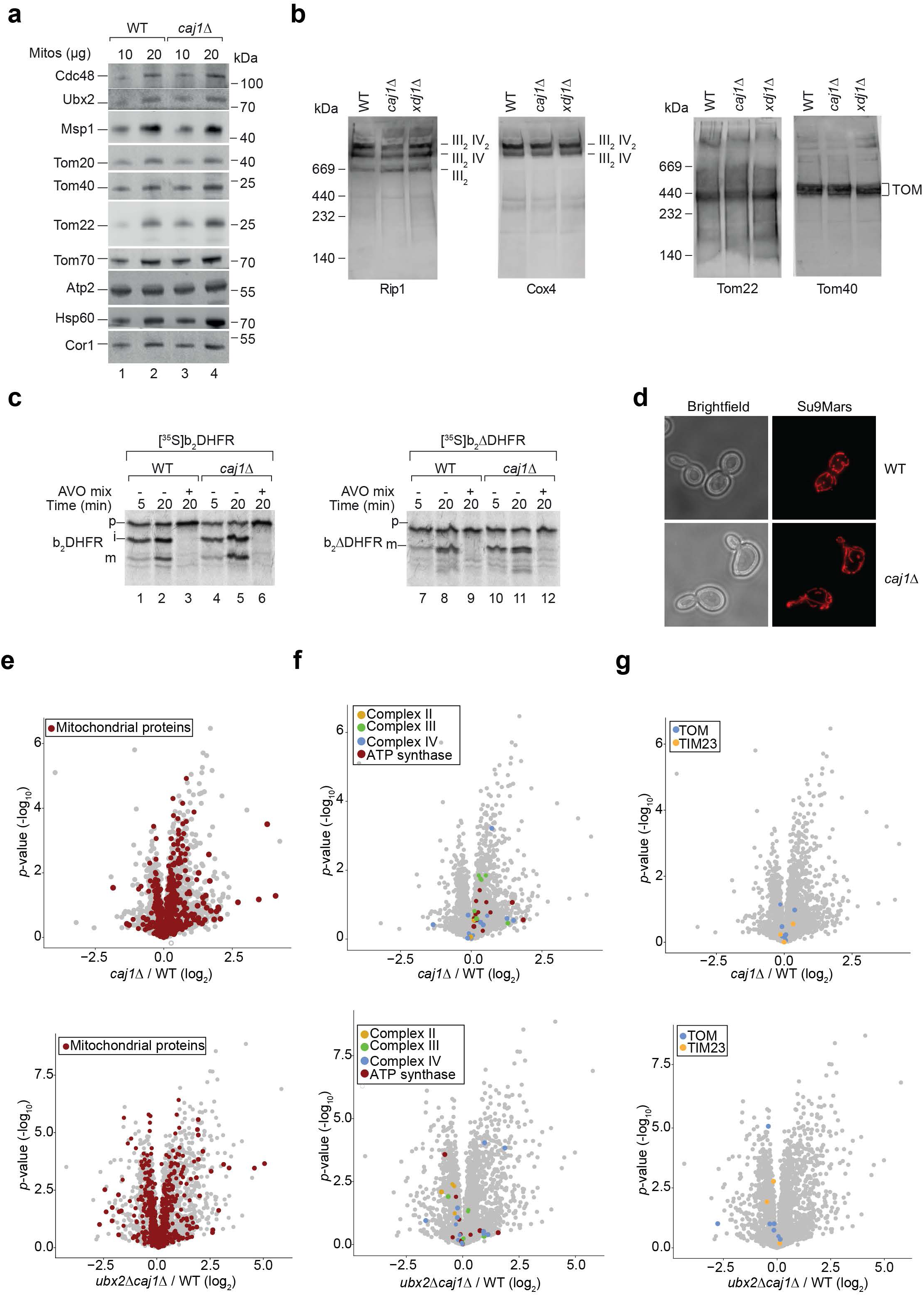
Characterisation of *caj1*Δ strain. (a) Wild-type (WT) and *caj1*Δ mitochondria were analysed by immunoblotting with the indicated antisera. (b) Wild-type (WT) and *caj1*Δ mitochondria were lysed with digitonin and protein complexes were analysed by blue native electrophoresis and immunoblotting with the indicated antisera. (c) Import of *b_2_*-DHFR or *b_2_*-ΔDHFR into WT and *caj1*Δ mitochondria for the indicated time points. (d) WT and *caj1*Δ cells expressing Su9-Mars were analysed by fluorescence microscopy. Scale bars are 5 µm. **(e) – (g)** Wild-type (WT), *caj1*Δ and *ubx2Δ caj1*Δ cells were analysed by mass spectrometry. Mitochondrial proteins (e), respiratory chain subunits (f) and TOM and TIM23 subunits (g) were highlighted in the volcano plots. Cell extracts of four independent replicates were analysed by mass spectrometry. The fold change (log_2_) of *caj1*Δ or *ubx2Δ caj1*Δ versus WT is plotted against the p-value (-log_10_).

**Extended Data Figure 5.**
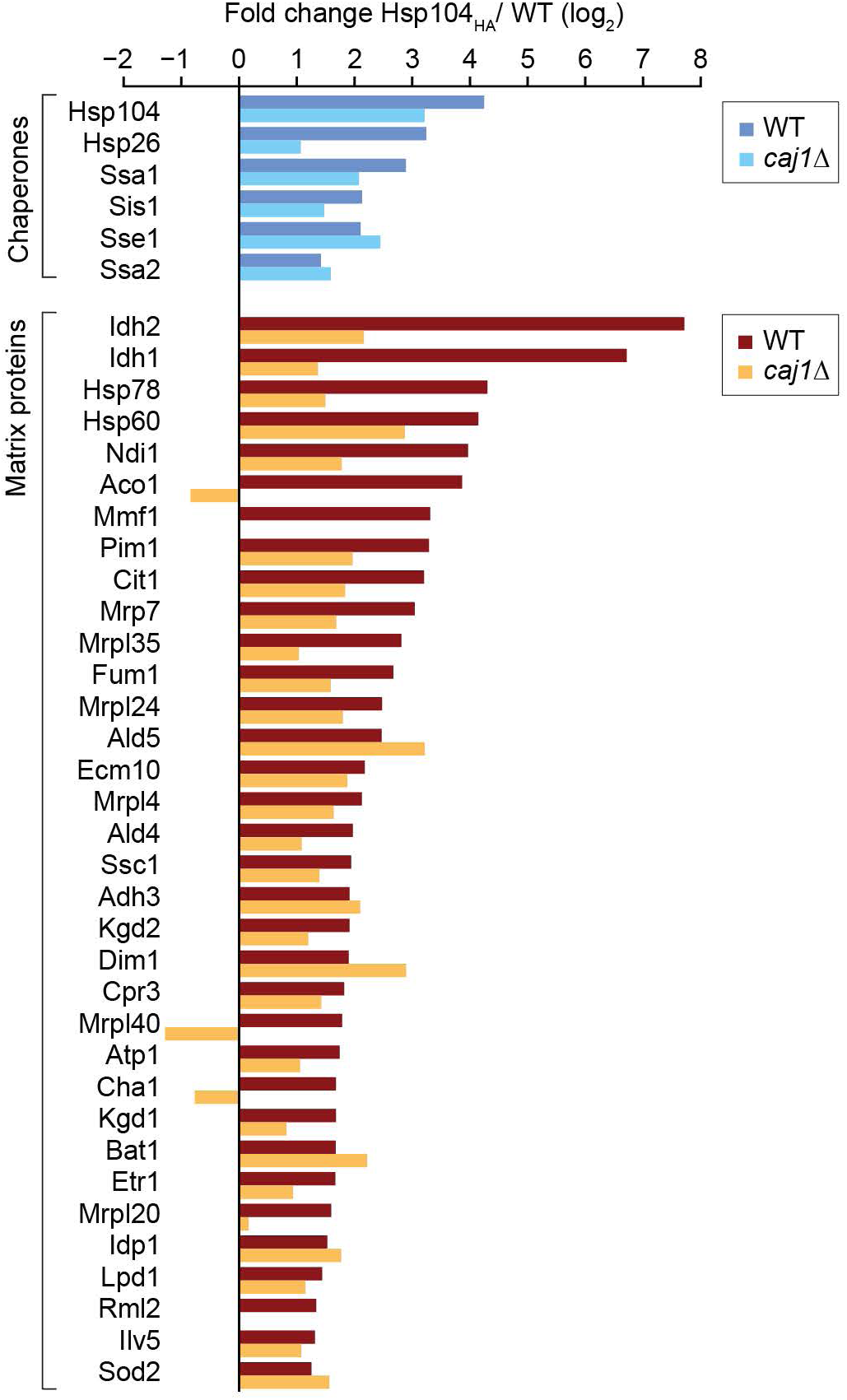
Caj1 promotes Hsp104 binding to MitoStores. Affinity purifications from wild-type (WT), Hsp104_HA_ and Hsp104_HA_ *caj1Δ* cells were analysed by mass spectrometry. Elution fractions of four independent replicates were analysed. Depicted are fold change (log_2_) values of the individual proteins binding to Hsp104_HA_ in the purification of Hsp104_HA_ versus WT (cut off > 1 (log_2_), dark blue, chaperones; dark red, matrix proteins) compared to Hsp104_HA_ *caj1Δ* versus WT (light blue, chaperones; orange, matrix proteins).

## SUPPLEMENTARY INFORMATION

**Supplemental Tables, provided as Excel files:**

**Table S1** | List of proteins identified of proteins biotinylated of TurboID fused to Tom70 purified via streptavidin beads and analysed by quantitative MS.

**Table S2** | List of proteins identified in the affinity purification of Tom70_HA_ in cell extracts by quantitative MS.

**Table S3** | List of proteins identified in wild-type, *caj1Δ* and *ubx2Δ caj1Δ* cell extracts by quantitative MS.

**Table S4** | List of proteins identified in the affinity purification of wild-type (WT), GFP-tagged Caj1 with or without treatment with CCCP from cell extracts by quantitative MS.

**Table S5** | List of proteins identified in the affinity purification of wild-type (WT), Hsp104_HA_ with CCCP and Hsp104_HA_ *caj1Δ* with CCCP from cell extracts by quantitative MS.

**Table S6** | Yeast strains used in this study.

**Table S7** | Plasmids used in this study.

**Table S8** | Antisera used in this study.

